# RNA exosome subunit identity shapes neuronal vulnerability and transcriptome architecture

**DOI:** 10.64898/2026.12.07.772096

**Authors:** Lauryn A. Higginson, Matthew J. Wade, Mayra Rodriguez, Andy Barillas, Yueran Xiong, Kevin He, Guillaume F. Chanfreau, Derrick J. Morton

## Abstract

The RNA exosome is an essential ribonucleolytic complex that processes and degrades RNA. Although the RNA exosome is ubiquitously expressed, recessive mutations in genes encoding individual subunits cause distinct tissue-specific disorders, several of which predominantly affect the nervous system. Whether these mutations disrupt common RNA processing functions or produce distinct molecular consequences remains poorly understood. Here, we investigate how disease-associated mutations in three RNA exosome subunits, *Rrp4* (*EXOSC2*), *Rrp40* (*EXOSC3*), and *Rrp45* (*EXOSC9*), affect neuronal integrity and transcriptome regulation in *Drosophila*. We find that pathogenic mutations in individual subunits produce distinct organismal and neuronal phenotypes. *Rrp40* mutants exhibit severe early locomotor impairment and age-dependent mushroom body abnormalities, whereas *Rrp45* mutants develop delayed locomotor deficits without comparable mushroom body defects. *Rrp4* mutants exhibit reduced viability but relatively limited neuronal phenotypes. These mutations produce widespread or selective reductions in RNA exosome subunit abundance, with reduced Rrp45 abundance emerging as a shared molecular feature of all three mutants. Long-read RNA sequencing reveals widespread transcript accumulation and mutation-dependent alterations in mRNA 3’ untranslated region (UTR) architecture, with *Rrp40* mutants exhibiting the most extensive 3’ UTR isoform shortening. Notably, increased *CaMKII* transcript abundance masks depletion of the extended 3’ UTR isoform and coincides with a pronounced reduction in CaMKII protein levels. Together, these findings demonstrate that RNA exosome subunit identity shapes neuronal vulnerability and transcriptome architecture, revealing consequences of impaired RNA surveillance that extend beyond changes in overall transcript abundance.

## Introduction

Multiprotein complexes function through the coordinated activities of their constituent subunits, yet disruption of individual components does not necessarily produce equivalent biological consequences^1^. This distinction is especially true for the RNA exosome, a conserved multi-subunit ribonucleolytic complex whose individual subunits contribute to the processing and degradation of a variety of RNAs^2–5^. Recessive mutations in genes encoding distinct RNA exosome subunits cause genetically distinct human disorders, several of which are characterized by prominent neurological defects^6–9^. Whether these mutations compromise a common set of molecular functions or produce subunit-specific defects that contribute to their divergent phenotypes remains poorly understood.

The RNA exosome consists of a nine-subunit structural complex that associates with catalytic ribonucleases and regulatory cofactors and adaptors to coordinate RNA processing and degradation^5, 10–13^. The structural components of the complex are organized into a three-subunit cap and six-subunit ring that together form a conserved architecture that is involved in RNA substrate recognition. Individual RNA exosome subunits occupy distinct structural positions and contribute different interaction surfaces for regulatory cofactors, adaptor-associated proteins, and RNA substrates^13–17^. The exozyme model proposes that RNA exosome subunits can assemble into compositionally distinct complexes with specialized functions and RNA substrate specificities^18^. However, whether individual structural subunits possess distinct functions outside the canonical RNA exosome complex remains unestablished. Disease-associated mutations have been identified in several RNA exosome genes, including *EXOSC2*, *EXOSC3*, and *EXOSC9*. Mutations in *EXOSC2*, which encodes a cap subunit, cause a novel syndrome characterized by <u>S</u>hort stature, <u>H</u>earing loss, <u>R</u>etinitis pigmentosa, and distinctive <u>F</u>acies (SHRF), with mild cerebellar atrophy^19^. In contrast, mutations in *EXOSC3*, which encodes a cap subunit, and *EXOSC9*, which encodes a core subunit, cause different subtypes of a neurological disorder, Pontocerebellar Hypoplasia types 1b and 1d^20–22^, respectively. Although each disease-linked subunit associates within the same complex, these disorders have distinct clinical manifestations, suggesting that the consequences of RNA exosome dysfunction may depend on the affected subunit.

The nervous system appears particularly sensitive to perturbations in RNA exosome function. Studies in model organisms and human cellular systems have demonstrated requirements for RNA exosome components in neuronal development, maintenance, and survival^23–26^. In *Drosophila*, Rrp40 (human EXOSC3) variants impair neuronal function, alter brain architecture, and cause progressive neurodegeneration, accompanied by rRNA processing defects and widespread changes in RNA abundance^23, 24, 26^. These findings establish an important role for RNA exosome activity in maintaining neuronal integrity but also raise a broader question: do mutations in other disease-associated subunits produce comparable defects? Studies in multicellular organisms *in vivo* have investigated individual RNA exosome components independently^23, 24, 26^, limiting our understanding of whether neurological abnormalities arise from shared disruption of RNA exosome function or distinct molecular consequences associated with particular subunits. Direct comparisons of disease-associated mutations within a common experimental system are therefore needed to define the relationship between RNA exosome composition, neuronal vulnerability, and transcriptome organization.

One potential source of functional divergence is the effect of individual RNA exosome subunits on RNA abundance and architecture. Although the RNA exosome participates in the maturation and turnover of numerous RNAs^3^, its contributions to the representation of individual mRNA isoforms remain incompletely understood. Alternative cleavage and polyadenylation generate transcripts with distinct 3’ untranslated regions (3’ UTRs) that contain regulatory elements influencing mRNA stability, localization, and translation. This diversity is particularly prominent in the nervous system, where alternative 3’ UTR isoforms contribute to neuronal gene expression and function^27–29^. Recent work demonstrated that the poly(A) tail exosome targeting (PAXT) adaptor complex recognizes a combination of 5’ splice site and poly(A) junction features to promote selective transcript degradation by the RNA exosome^30^, establishing that RNA processing signals can also specify RNA fate. These findings raise the possibility that disease-associated RNA exosome mutations alter the relative abundance of mRNA 3’ UTR isoforms through differential RNA surveillance, rather than changes in RNA processing alone. However, whether mutations in individual RNA exosome subunits produce distinct effects on mRNA 3’ UTR architecture remains unknown.

Here, we use *Drosophila* to directly compare disease-associated mutations in three conserved RNA exosome subunits: Rrp4 (EXOSC2), Rrp40 (EXOSC3), and Rrp45 (EXOSC9). We integrate neuronal phenotyping, analysis of RNA exosome subunit abundance, and long-read transcriptome profiling to investigate how mutations in distinct structural components affect neuronal integrity and transcriptome architecture. Our findings show that individual mutations produce shared and distinct molecular consequences, and that the extent of transcriptomic disruption does not necessarily predict neuronal vulnerability. Importantly, we demonstrate that the consequences of RNA exosome dysfunction extend beyond changes in overall transcript abundance to alterations in mRNA 3’ UTR architecture. By examining individual neuronal transcripts, we uncover opposing changes in mRNA isoform abundance, revealing that transcript accumulation can mask isoform-specific depletion. Notably, depletion of the extended *CaMKII* 3’ UTR isoform coincides with a significant reduction in CaMKII protein levels despite substantial accumulation of *CaMKII* mRNA. These findings reveal a disconnect between transcript abundance and protein abundance. Together, these findings highlight the importance of RNA exosome subunit identity in determining neuronal vulnerability and establish a role for the RNA exosome in maintaining transcriptome architecture beyond controlling RNA abundance.

## Results

### RNA exosome subunits are differentially required for proper brain and eye development

To investigate whether individual RNA exosome subunits have distinct requirements in the nervous system, we focused on three conserved structural components of the complex associated with human disease (**Fig. 1A**). Pathogenic variants in several RNA exosome subunits cause distinct tissue-specific disorders, including neurological diseases associated with EXOSC2, EXOSC3, and EXOSC9^19, 20, 31^. Among these three subunits, the subunit EXOSC2 (Rrp4 in *Drosophila*) exhibits the greatest sequence conservation between humans and flies. The cap subunits, EXOSC2 (Rrp4) and EXOSC3 (Rrp40 in *Drosophila*) contain S1 and KH RNA binding domains, whereas the core subunit EXOSC9 (Rrp45 in *Drosophila*) contains an RNase PH-like domain. Amino acid sequence alignments of human and *Drosophila* RNA exosome proteins reveal conservation across all three subunits, with EXOSC2 showing the highest overall sequence similarity (**Fig. 1B**). In particular, the S1 domain of EXOSC2 shows 92% similarity between humans and *Drosophila*, compared with 82% for EXOSC3. The RNase PH-like domain of EXOSC9 exhibits 62% similarity. These analyses highlight the evolutionary conservation of structural domains of disease-associated RNA exosome subunits.

**Figure 1.**
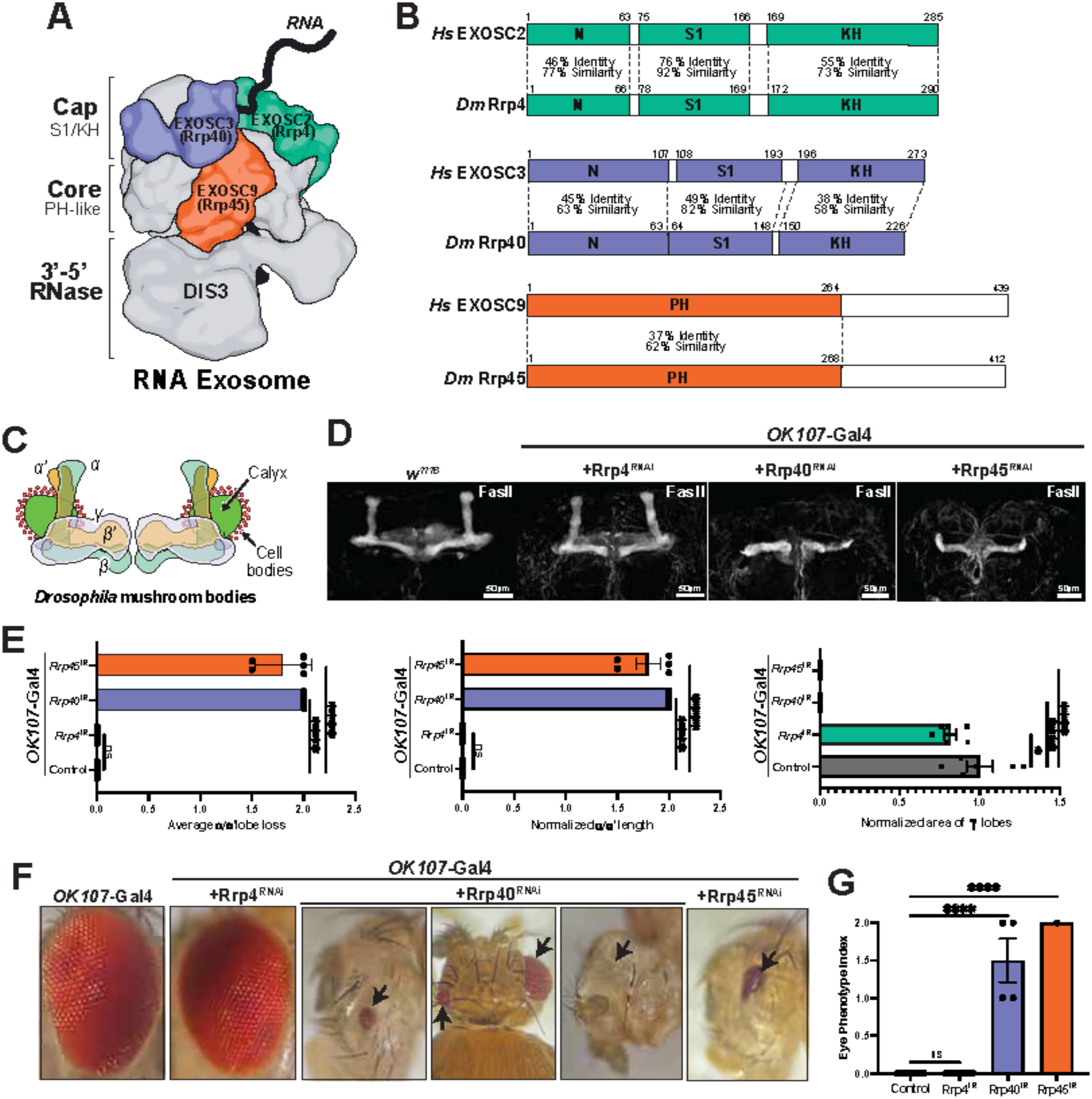
RNA exosome depletion of distinct subunits alters proper mushroom body and eye development. **(A)** The RNA exosome is an evolutionarily conserved ribonuclease complex composed of nine structural subunits termed exosome components (EXOSC1-9) - three cap subunits, six core subunits, and a catalytic base subunit: Dis3. This schematic of the RNA exosome highlights cap subunits EXOSC2 (teal) and EXOSC3 (purple), and core subunit EXOSC9 (orange) **(B)** The highlighted cap subunits EXOSC2 (fly Rrp4) and EXOSC3 (fly Rrp40) consist of three domains: an N-terminal domain (N), an S1 putative RNA binding domain, and a putative RNA binding KH (K homology) domain. The core subunit EXOSC9 (fly Rrp45) consists of a single PH-like domain. The percent identity/similarity between the human and Drosophila domains is indicated. **(C)** A schematic of the *Drosophila* mushroom body highlighting the α/ α’, β/ β’, and γ lobes. The Kenyon cell bodies comprising the mushroom body are depicted in orange surrounding the Calyx structure (green). **(D)** Confocal max intensity projection images of mushroom body structures labeled with anti-fasciclin II (fasII) antibody in wildtype (WT/WT) and *Rrp4*, *Rrp40*, and *Rrp45* RNAi-depleted brains from aged (Day 14) flies. **(E)** Quantification of mushroom body structures region of interest area from FasII labeling in Day 14 brains from WT/WT and RNA exosome-depleted flies, normalized to WT/WT values. Data correspond to images in (D). *p-value < 0.05; **p<0.01, ***p<0.001, ****p<0.0001; ns, not significant. **(F)** Brightfield images of wildtype control and RNA exosome-depleted fly eyes. **(G)** Quantification of the reduction in fly eye area in RNA exosome-depleted flies normalized to wildtype controls. Data correspond to images in (F). *p-value < 0.05; **p<0.01, ***p<0.001, ****p<0.0001; ns, not significant.

Pathogenic variants in EXOSC3 and EXOSC9 cause distinct subtypes of Pontocerebellar Hypoplasia, whereas EXOSC2 variants cause a multisystem disorder characterized by abnormalities that include retinitis pigmentosa and variable neurological involvement^19, 20, 31^. These differences in clinical presentation raise the possibility that individual RNA exosome subunits have distinct requirements during nervous system development. To investigate this possibility, we independently depleted *Rrp4*, *Rrp40*, and *Rrp45* in *Drosophila*. Because broad neuronal depletion of RNA exosome components is lethal in flies^26^, we focus on the mushroom bodies, paired brain structures involved in learning and memory that are not required for organismal survival ^32, 33^. The mushroom bodies comprise α/α’, β/β’, and γ lobes (**Fig. 1C**).

We used RNA interference (RNAi) driven by *OK107-*Gal4 to deplete each subunit in mushroom body neurons and examined lobe morphology by FasII immunostaining (**Fig. 1D, E**). Depletion of either *Rrp40* or *Rrp45* produces severe mushroom body abnormalities, including nearly complete loss of the α/α lobes and a pronounced reduction in γ lobe area (**Fig. 1D**). Quantification confirms significant morphological defects following depletion of either subunit compared to controls (**Fig. 1E**). In contrast, *Rrp4* depletion produces comparatively limited structural abnormalities, with no significant loss of the α/α lobes but a modest, statistically significant reduction in the γ lobe area. The Rrp40 phenotype is consistent with our previously reported observations^23, 26^. These findings reveal differential requirements for individual RNA exosome subunits in maintaining mushroom body architecture, with depletion of *Rrp40* and *Rrp45* producing substantially more severe morphological defects than depletion of *Rrp4*.

We next examined whether these differences extended to the developing eye, another tissue in which RNA exosome function has been implicated. Because *OK107-*Gal4 also drives expression outside the mushroom bodies, including the eye^34^, we examined whether depletion of individual RNA exosome subunits also affects eye morphology (**Fig. 1F, G**). Consistent with the differences observed in mushroom body morphology, *Rrp40* and *Rrp45* depletion produce pronounced rough-eye phenotypes and a substantial reduction in eye size, whereas *Rrp4* depletion causes no obvious defects. Interestingly, eye abnormalities are frequently asymmetric, with one eye more severely affected than the other (**Fig. 1F**). Quantification using an eye phenotype severity index (**Fig. S1A**) confirms significant defects following Rrp40 and Rrp45 depletion, with Rrp45 producing the most severe phenotype (**Fig. 1G**). Although *OK107*-driven *Rrp4* RNAi does not produce an obvious eye phenotype, depletion using the eye-specific *eyeless*-Gal4 driver results in abnormal outgrowths resembling those previously reported^35^ (**Fig. S1B**). These observations suggest that the morphological consequences of Rrp4 depletion depend at least in part on the spatial or temporal context of RNAi expression.

Together, these findings reveal distinct requirements for RNA exosome subunits in mushroom body and eye development. Despite high evolutionary conservation of the complex, *Rrp4* depletion produces comparatively limited morphological abnormalities under the *OK107*-Gal4 driver, whereas depletion of *Rrp40* or *Rrp45* severely disrupts both structures. These findings suggest that each tissue may have distinct sensitivity to disruption of particular RNA exosome components. The emergence of eye abnormalities following *Rrp4* depletion with a different Gal4 driver further suggests that these phenotypic differences are influenced by the cellular context of subunit depletion.

### Disease-associated RNA exosome mutations produce distinct neuronal phenotypes

To determine whether mutations in different RNA exosome subunits produce comparable neurological phenotypes, we examined *Drosophila* models of disease-associated substitutions in Rrp4 (EXOSC2), Rrp40 (EXOSC3), and Rrp45 (EXOSC9). These proteins occupy distinct positions within the RNA exosome complex, with Rrp4 and Rrp40 forming part of the cap and Rrp45 contributing to the core ring (**Fig. 2A**). We focused on conserved amino acid substitutions corresponding to human EXOSC2-G30V, EXOSC3-G31A, and EXOSC9-L14P, modeled by Rrp4-G33V, Rrp4-G11A, and Rrp45-V20P, in flies, respectively (**Fig. 2B**). These variants are associated with distinct human disorders including SHRF^19^, and Pontocerebellar Hypoplasia types 1b and 1d^20–22^.

**Figure 2.**
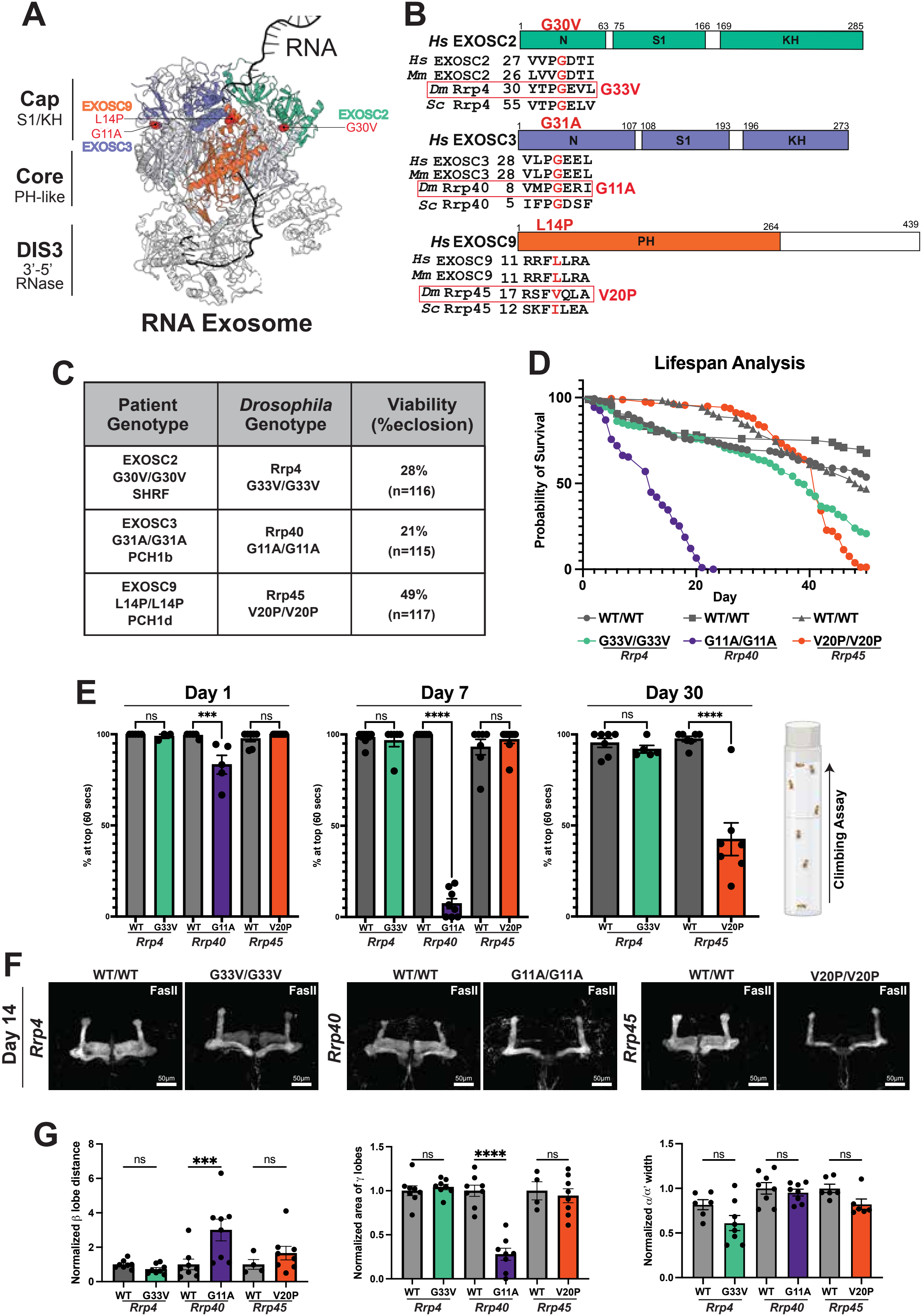
Distinct RNA exosome subunits differentially cause age-dependent neurological phenotypes. **(A)** Structural view of the RNA exosome with labeled missense mutations in EXOSC2 (teal), EXOSC3 (purple), and EXOSC9 (orange). Positions of amino acid substitutions are denoted in red. Structures were rendered from the cryo-EM structure of the human nuclear RNA exosome-MTR4 complex (PDB 6D6Q^4, 14^). **(B)** Domain structures of human EXOSC2, EXOSC3, and EXOSC9 proteins highlighting the amino acid changed identified in individuals with RNA exosome-linked disease (red). Alignments are shown for the yeast, Drosophila, mouse, and human sequences surrounding the amino acids altered in disease. Amino acid changes in Cap subunits EXOSC2 and EXOSC3 are in the N-terminal (N), S1 putative RNA-binding domain, and putative RNA-binding KH (K homology) domains. Amino acid changes in the EXOSC9 Core subunit are in the PH-like domain (PH). **(C)** Chart highlighting patient genotypes in each RNA exosome subunit (EXOSC2, EXOSC3, and EXOSC9) and the corresponding *Drosophila* genotype (Rrp4, Rrp40, and Rrp45) for the CRISPR/Cas9 genetically engineered flies. Viability of RNA exosome mutant flies was measured as % eclosion, defined as the proportion of flies that survived to the adult stage. (n>100) **(D)** Kaplan-Meier curve depicting probability of survival (n =100) for Rrp4, Rrp40, and Rrp45 mutants (G33V/G33V, G11A/G11A, and V20P/V20P) compared to wildtype controls from Day 1 to Day 50 in adult flies. (n=100) **(E)** Locomotor activity was measured by the % of individual flies (n = 100) at the top of a 15mL cylinder after 60 seconds. Locomotor activity was measure at Day 1, Day 7, and Day 30 aged adult flies. * ****p<0.0001; ns, not significant. **(F)** Confocal max intensity projection images of mushroom body structures labeled with anti-fasciclin II (fasII) antibody in wildtype (WT/WT) and *Rrp4*, *Rrp40*, and *Rrp45* mutant fly (G33V/G33V, G11A/G11A, V20P/V20P) brains from aged (Day 14) flies. **(G)** Quantification of mushroom body α lobe thinning, β lobe distance and γ area normalized to WT controls. Data correspond to images in (F). *p-value < 0.05; **p<0.01, ***p<0.001, ****p<0.0001; ns, not significant.

We first examined the effects of these mutations on organismal viability and survival. All three mutations reduce viability, with eclosion rates of 28% for Rrp4-G33V/G33V, 21% for Rrp40-G11A/G11A, and 49% for Rrp45-V20P/V20P (**Fig. 2C**). Lifespan analysis reveals further differences in mutants (**Fig. 2D**). Rrp4-G11A/G11A exhibits the most pronounced reduction in survival, with lethality by approximately day 22. In contrast, Rrp4-G33V/G33V and Rrp45-V20P/V20P survive considerably longer, although their survival trajectories differ. These findings indicate that pathogenic variants in individual RNA exosome subunits have distinct consequences for organismal viability and longevity.

To assess locomotor performance, we performed negative geotaxis assays on days 1, 7, and 30 (**Fig. 2E**). Rrp40-G11A/G11A flies show impaired climbing performance as early as day 1, followed by a pronounced decline by day 7. In contrast, Rrp4-G33V/G33V and Rrp45-V20P flies exhibit a significant reduction in climbing performance relative to their corresponding controls, whereas Rrp4-G33V/G33V flies maintain performance compared to control flies. Rrp40-G11A/G11A flies could not be evaluated at d30 because of their shortened lifespan. Thus, the three mutations produce distinct locomotor phenotypes, with early impairment of Rrp40-G11A/G11A, delayed impairment in Rrp45-V20P, and comparatively preserved locomotor performance in Rrp4-G33V/G33V flies.

We next examined whether these differences in locomotor performance are accompanied by structural abnormalities in mushroom bodies, brain structures involved in learning and memory. At day 1, immunostaining for Fasciclin II (FasII) reveals that the β-lobes of Rrp40-G11A/G11A mutants extend toward the midline, with some brains exhibiting β-lobe fusion, consistent with our previous observations (**Fig. S2**). In contrast, by day 14, immunostaining for FasII in Rrp40-G11A/G11A mutants exhibits increased separation of β-lobes and reduced lobe area (**Fig. 2F, G**). This morphological change between day 1 and day 14 suggests progressive loss of mushroom body axons rather than a static defect in lobe organization. Quantification of day 14 mushroom bodies confirms significant differences in lobe separation and area compared to controls. Rrp4-G33V/G33V and Rrp45-V20P mutants exhibit no significant changes in lobe separation and area at day 14; however, we did observe reduced γ lobe staining in Rrp45-V20P/V20P. These data suggest that Rrp40-G11A/G11A produces both early abnormalities in mushroom body architecture and subsequent axonal degeneration, distinguishing its structural phenotype from those of Rrp4-G33V/G33V and Rrp45-V20P/V20P mutants.

Together, these findings demonstrate that disease-associated mutations in *Rrp4*, *Rrp40*, and *Rrp45* produce distinct organismal and neuronal phenotypes despite affecting components of the same RNA processing complex. Rrp40-G11A/G11A causes severe early locomotor impairment and progressive changes in mushroom body morphology, consistent with axonal degeneration between days 1 and 14. In contrast, Rrp45-V20P/V20P produces delayed locomotor deficits without comparable mushroom body abnormalities at day 14, whereas Rrp4-G33V/G33V exhibits reduced viability but relatively limited locomotor and mushroom body phenotypes. These findings suggest that individual RNA exosome subunits contribute differently to neuronal integrity, with disease-associated mutations differing in the timing and severity of their neurological consequences.

### Amino acid substitutions differentially alter RNA exosome subunit abundance

To determine whether disease-associated amino acid substitutions differentially affect RNA exosome subunit protein abundance, we performed immunoblotting of seven of the nine structural RNA exosome subunits, including all three cap subunits (Csl4, Rrp4, Rrp40) and four core subunits (Ski6, Rrp46, Mtr3, and Rrp45) in adult head tissue from mutant and wildtype flies. Analysis of subunit levels in Rrp4-G33V/G33V, Rrp40-G11A/G11A, and Rrp45-V20P/V20P mutants reveals distinct patterns of subunit abundance depending on the subunit affected (**Fig. 3A**). Quantification shows that Rrp40-G11A/G11A mutants exhibit significant reductions in the abundance of all seven examined subunits, including Rrp40. (**Fig. 3B**). In contrast, Rrp45-V20P/V20P reduces Rrp4 and Rrp45 abundance without significantly changing the other five subunits examined, whereas Rrp4-G33V/G33V selectively reduces Rrp45 abundance without significantly altering the levels of the other subunits. Notably, Rrp45 is the only structural subunit whose abundance is significantly reduced in all three mutant backgrounds.

**Figure 3.**
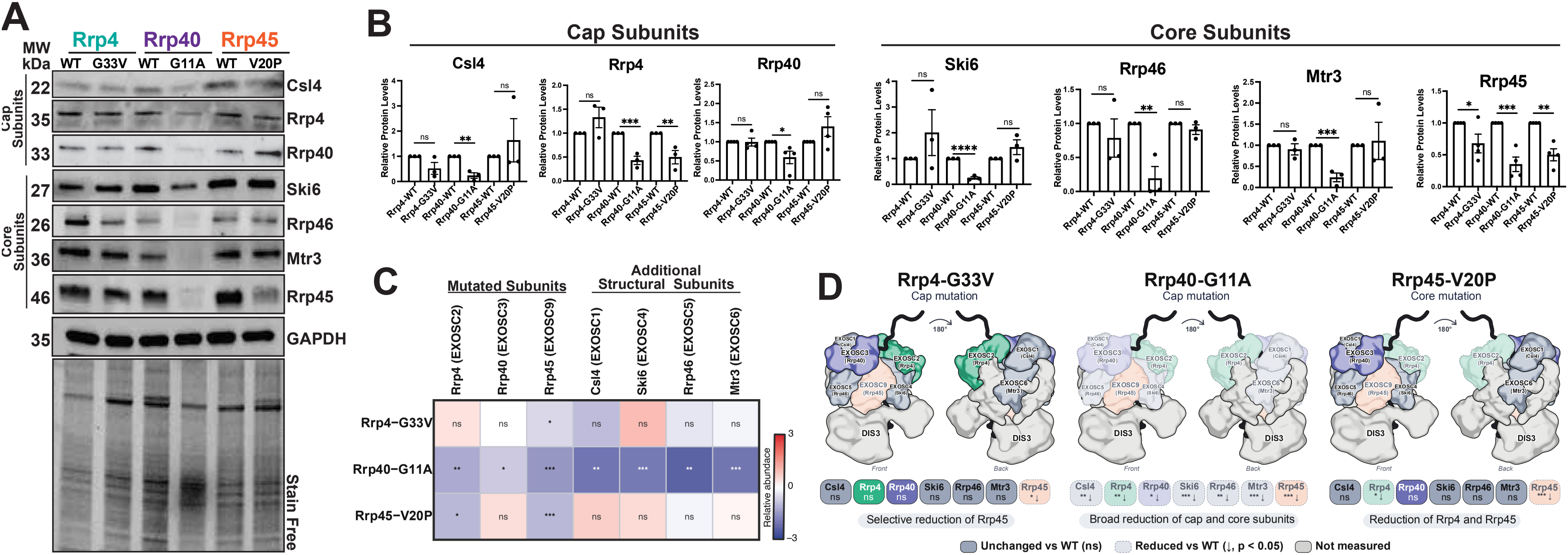
Disease-associated amino acid substitutions differentially alter RNA exosome subunit abundance. **(A)** Representative immunoblots of three cap subunits (Csl4, Rrp4, Rrp40) and four core subunit (Ski6, Rrp46, Mtr3, Rrp45) in adult tissue from Rrp4-G33V/G33V, Rrp40-G11A/G11A, and Rrp45-V20P/V20P mutants and their corresponding wildtype controls. GAPDH served as the loading control, and stain-free total protein images is shown as loading controls. **(B)** Quantification of RNA exosome subunit protein abundance normalized to total protein levels and compared to WT/WT controls. Data represent mean ±SEM from n = 3 independent replicates. Statistical significance was determined by one-way ANOVA. (*p<0.05, **p<0.01, ***p<0.001; ns, not significant). **(C)** Heatmap illustrating relative RNA exosome subunit abundance in Rrp4-G33V/G33V, Rrp40-G11A/G11A, and Rrp45-V20P/V20P mutants compared to their corresponding WT controls. Subunits are grouped according to those harboring disease-associated substitutions and additional structural subunits examined. Red and blue indicate increased and decreased relative protein abundance, respectively. Statistical significance is indicated as in (B). **(D)** Structural representation of the RNA exosome illustrating mutation-dependent changes in subunit abundance. Front and back views (180° rotation) depict the spatial distribution of affected subunits within the complex. Solid coloring indicates no significant reduction, and gray indicates components not examined. Rrp4-G33V/G33V selectively reduces Rrp45 abundance, Rrp40-G11A/G11A broadly reduces the abundance of all seven examined cap and core subunits, and Rrp45-V20P/V20P reduces Rrp4 and Rrp45 abundance. Boxes below each structural representation summarize the statistical significance and direction of changes in individual subunit abundance.

To compare these changes among genotypes, we generated a heatmap illustrating relative subunit abundance in each mutant compared with the corresponding wildtype control (**Fig. 3C**). Rrp40-G11A/G11A exhibits the broadest reduction in subunit abundance, whereas Rrp45-V20P/V20P produces a more restricted pattern of reduction. To visualize the spatial distribution of these changes within the RNA exosome, we mapped alterations in subunit abundance onto structural representations of the complex (**Fig. 3D**). This analysis illustrates that the consequences of individual amino acid substitutions extend beyond the structural region harboring the mutation. While Rrp40-G11A/G11A exhibits widespread reductions in both cap and core subunits, Rrp45-V20P/V20P selectively affects one subunit within each structural region. Similarly, the Rrp4-G33V/G33V substitution selectively reduces Rrp45 abundance despite these subunits not forming a direct structural interface. These observations indicate that the effects of individual amino acid substitutions on RNA exosome subunit abundance are not restricted to structurally adjacent components.

Together, these findings demonstrate that disease-associated substitutions in individual RNA exosome subunits produce distinct effects on the abundance of other components of the complex. Rrp40-G11A/G11A causes the most extensive reduction in subunit abundance, consistent with the severity of the associated organismal and neuronal phenotypes, whereas Rrp4-G33V/G33V and Rrp45-V20P/V20P produce more selective changes. Although measurements of steady-state subunit abundance alone do not establish the stability or catalytic activity of the assembled RNA exosome, these findings raise the possibility that individual mutations differently compromise RNA exosome function. We therefore investigated whether these distinct molecular effects are accompanied by differences in transcriptomic regulation.

### Pathogenic RNA exosome variants produce distinct transcriptomic signatures in the adult brain

To determine whether the distinct neuronal phenotypes associated with Rrp4-G33V/G33V, Rrp40-G11A/G11A, and Rrp45-V20P/V20P reflect differences in gene expression, we performed long-read Nanopore RNA sequencing of adult heads from each mutant and their corresponding controls. Principal component analysis (PCA) reveals genotype-dependent differences in transcriptome profiles, with Rrp40-G11A/G11A and Rrp45-V20P/V20P exhibiting greater separation from their respective controls than Rrp4-G33V/G33V (**Fig. 4A**). Differential expression analysis identified 297 transcripts in Rrp4-G33V/G33V (230 increased and 67 decreased), 2,108 in Rrp40-G11A/G11A (1,728 increased and 380 decreased), and 1,555 in Rrp45-V20P/V20P (1,356 increased and 199 decreased) (**Fig. 4B**). Thus, all three mutations predominantly increased steady-state transcript abundance, although the magnitude of transcriptome disruption differed substantially among mutants.

**Figure 4.**
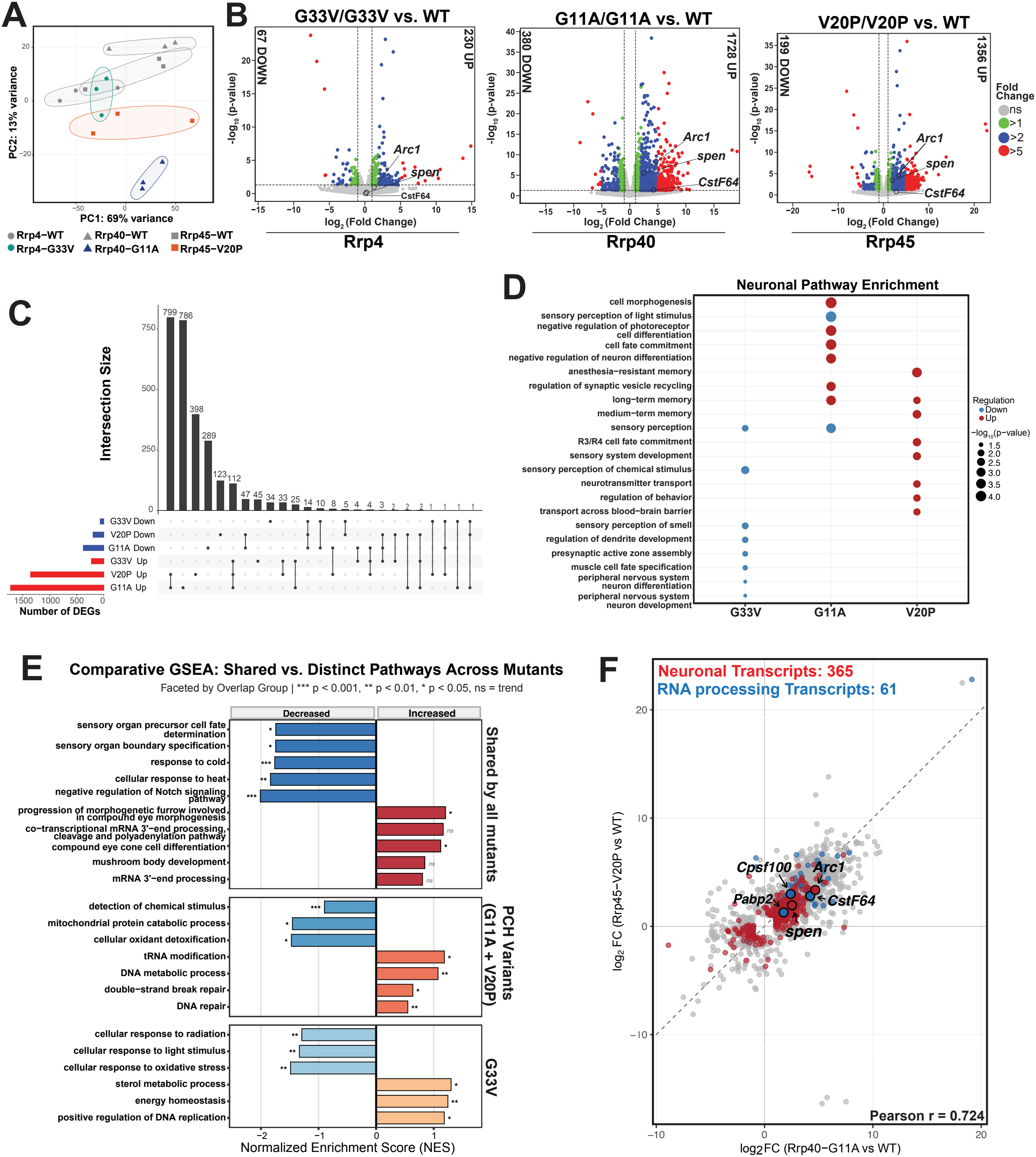
Differential expression analysis reveals a spectrum of transcriptomic dysregulation in distinct RNA exosome mutants. **(A)** Principal component analysis of the transcriptomic profiles of Rrp4, Rrp40, and Rrp45mutants and wildtype controls. Rrp40-G11A (blue), and Rrp45-V20P (orange) cluster independently, while Rrp4-G33V (teal) clusters with WT controls (gray). **(B)** Differential expression analysis (DESeq2) results comparing RNA exosome mutants to wildtype controls illustrated as volcano plots. Differentially expressed genes (DEGs) with a p-value < 0.05 that have a |log2FC| > 1 (green),>2 (blue), and >5 (red). The number of significant transcripts that are up or down is denoted in black. **(C)** Comparative analysis of increased (red) and decreased (blue) DEGs across each RNA exosome mutant (Rrp4-G33V, Rrp40-G11A, and Rrp45-V20P). Intersections are shown as circles connected by vertical lines, and the number of DEGs at each intersection is indicated by intersection size. **(D)** Dot plot of genes associated with neuronal-enriched pathways in each RNA exosome mutant compared to wildtype controls. The GO terms are highlighted on the y-axis. The terms are highlighted in red for upregulated and blue for downregulated. The significance of these changes is represented by the circle size, which indicates -log_10_(p-value). **(E)** Gene set enrichment analysis (GSEA) of the shared and distinct pathways across mutants is represented as a bar plot of the normalized enrichment score. Transcripts that are shared by all mutants are depicted by dark pigmentation in red (increased) or blue (decreased). GSEA was performed on transcripts shared by all mutants, Pontocerebellar Hypoplasia-specific mutants (Rrp40-G11A/G11A or Rrp45-V20P/V20P), and SHRF-specific mutant (Rrp4-G33V/G33V). (*p<0.05, **p<0.01, ***p<0.001; ns not significant) **(F)** Correlation of differential expression across Rrp40-G11A and Rrp45-V20P. Neuronal transcripts are depicted in red, and RNA processing transcripts are depicted in blue. The Pearson r = 0.724, suggesting a correlation between transcriptomic changes in both PCH mutants.

Despite these differences, comparison of differentially expressed transcripts reveals both shared and mutation-specific changes (**Fig. 4C**). Gene ontology (GO) enrichment analysis identified distinct neuronal processes affected by each mutation (**Fig. 4D**). Rrp4-G33V/G33V exhibits relatively limited enrichment of neuronal pathways, whereas Rrp40-G11A/G11A and Rrp45-V20P/V20P show broader changes involving neuronal development, sensory perception, and behavioral processes. These findings suggest that the greater transcriptomic disruption associated with Rrp40-G11A/G11A and Rrp45-V20P/V20P extends to transcripts important for neuronal integrity and function. In addition, GO enrichment analysis revealed increased expression of genes involved in protein ubiquitination in Rrp4-G33V/G33V, increased expression of genes involved in protein refolding and decreased expression of genes encoding protein-folding chaperones in Rrp40-G11A/G11A, and decreased expression of genes encoding proteasome complex components in Rrp45-V20P/V20P. Despite these distinct cellular responses, these results suggest a shared disruption of proteostasis due to RNA exosome dysfunction (**SFig3**).

To distinguish shared from mutation-specific biological responses, we performed comparative gene set enrichment analysis (GSEA) (**Fig. 4E**). Several pathways are similarly affected among all three mutants, including reduced enrichment of sensory organ development and neuronal differentiation programs. Notably, pathways associated with co-transcriptional mRNA 3’-end processing and cleavage/polyadenylation exhibit positive enrichment in all three mutants, although the broader mRNA 3’-end processing category does not reach statistical significance. Other pathways, including those associated with DNA repair and cellular stress responses, show more restricted enrichment patterns. These findings indicate that mutations in individual RNA exosome subunits produce overlapping but nonidentical changes in biological processes.

Given the established role of the RNA exosome in RNA maturation and degradation^36^, we further examined the relationship between transcriptomic changes in Rrp40-G11A/G11A and Rrp45-V20P/V20P, the two mutants exhibiting the most extensive differential expression. Their transcriptomic alterations are positively correlated (Pearson’s r = 0.724), indicating substantial similarity in the direction and magnitude of gene expression changes (**Fig. 4F**). Among the affected transcripts, we identified 365 transcripts associated with neuronal processes and 61 associated with RNA processing. To determine whether this relationship extends to the other RNA exosome mutants, we performed additional pairwise comparisons involving Rrp4-G33V/G33V (**Fig. S4A, B**). Transcriptomic changes in Rrp40-G11A/G11A and Rrp4-G33V/G33V are moderately correlated (Pearson’s r = 0.511), whereas Rrp4-G33V/G33V and Rrp45-V20P/20P exhibits a weaker correlation (Pearson’s r = 0.422). These comparisons include 312 neuronal and 48 RNA processing transcripts for Rrp40-G11A/G11A vs. Rrp4-G33V/G33V, and 201 neuronal and 50 RNA processing transcripts for Rrp4-G33V/G33V vs. Rrp45-V20P/V20P. Together, the pairwise analyses reveal the strongest transcriptomic correspondence between Rrp40-G11A/G11A and Rrp45-V20P/V20P, with more limited correspondence involving Rrp4-G33V/G33V.

Although the GO term associated with mRNA 3’-end processing is not significantly enriched (**Fig. 4E**), examination of individual genes within this functional category reveals selective increases in transcripts encoding mRNA 3’-end processing and regulatory factors (**Fig. S4C**). In Rrp40-G11A/G11A mutants, *CstF64* and *Pabp2* are significantly increased in abundance, along with *elav*, a neuronal RNA binding protein that regulates alternative polyadenylation and promotes neuronal 3’ UTR extension^37–39^. *Papb2* and *elav* are also significantly increased in abundance in Rrp40-V20P/V20P mutants, whereas none of these transcripts show significant increases in Rrp4-G33V/G33V mutants. These findings suggest that RNA exosome mutations differentially affect the expression of selected factors involved in mRNA 3’-end processing and regulation, even without significant enrichment of the broader functional category.

In addition to RNA processing factors, we identified split ends (*spen*) among the transcripts increased in abundance in all three mutants (**Fig. 4B, F**). *spen* encodes an RNA binding protein involved in developmental regulation, including eye development. Its shared increase in abundance is particularly notable given the mushroom body and eye abnormalities observed following RNA exosome depletion (**Fig. 1**) and the distinct mushroom body phenotypes associated with disease-linked mutations (**Fig. 2**). These observations prompted us to investigate whether altered *spen* expression contributes to the neuronal and eye phenotypes associated with RNA exosome dysfunction.

### *Spen* depletion disrupts mushroom body and eye morphology

To determine whether *spen* expression is required for proper mushroom body development, we depleted or overexpressed *spen* using the *OK107*-Gal4 driver. Depletion of *spen* causes pronounced mushroom body morphological abnormalities, whereas overexpression produces no detectable defects compared with wildtype controls (**Fig. 5A**). Examination of individual mushroom body lobes reveals a nearly complete loss of the α/α’ lobes following *spen* depletion (**Fig. 5B**). This preferential effect on the α/α’ lobes suggests that distinct mushroom body neuronal populations differ in their sensitivity to reduced *spen* expression. Notably. α/α’ mushroom body neurons are generated later than γ neurons during development^40^, raising the possibility that their increased sensitivity reflects differences in developmental timing or neuronal identity.

**Figure 5.**
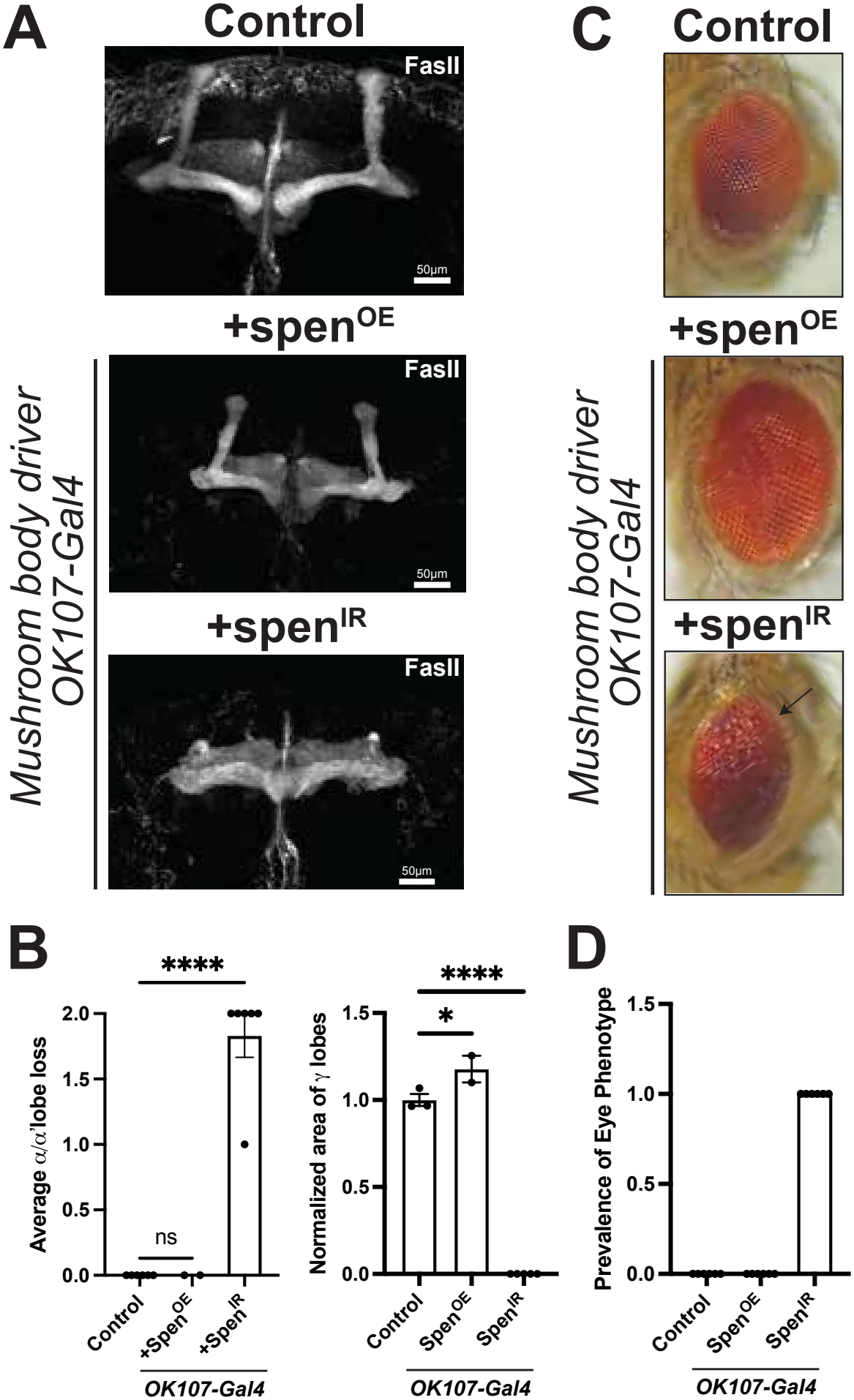
Spen is required for proper mushroom body and eye development. **(A)** Confocal max intensity projection images of mushroom body brain structures labeled with anti-fasciclin II (fasII) antibody in control flies and flies with depletion or overexpression of *spen* driven by OK107-Gal4 mushroom body driver. **(B)** Quantification of average lobe loss in control flies and flies with depletion or overexpression of *spen* (n=6). Statistical analysis was performed using one-way ANOVA. (****p<0.0001; ns not significant). **(C)** Representative brightfield eye images of control and flies with depletion or overexpression of *spen*. Depletion of spen causes a reduction of eye size and rough eye phenotype. **(D)** Quantification of eye phenotypes described in C.

Previous studies have shown that *spen* is required during pupal development for proper eye pigmentation and for pigment cell survival by preventing apoptosis^41^. Consistent with these findings, *spen* depletion produced a rough eye phenotype (**Fig. 5C-D**). In contrast, *spen* overexpression did not produce detectable changes in external eye morphology or pigmentation. Together, these findings identify a requirement for *spen* to maintain normal mushroom body and eye morphology, with reduced expression producing defects not reproduced by overexpression.

The requirement for *spen* in mushroom body morphology is particularly interesting given its increased transcript abundance in all three RNA exosome mutants. Although *spen* depletion produces morphological abnormalities resembling some consequences of RNA exosome depletion, increased *spen* expression is insufficient to reproduce these phenotypes. Thus, the relationship between altered *spen* abundance and RNA exosome-dependent neuronal defects remains unresolved. These findings identify spen as an RNA binding protein required for normal mushroom body morphology and raise the possibility that its expression or activity contributes to neuronal processes affected by RNA exosome dysfunction.

### RNA exosome dysfunction alters neuronal mRNA 3’ UTR architecture

While our analysis of *spen* identified a requirement for this RNA binding protein in mushroom body and eye morphology, changes in transcript abundance represent only one dimension of RNA exosome function. We therefore investigated whether disease mutations in *Rrp4*, *Rrp40*, and *Rrp45* also alter mRNA 3’ UTR architecture. Using long-read nanopore cDNA sequencing, we examined the representation of mRNA isoforms whose 3’ ends aligned with annotated *Drosophila* polyadenylation sites (**Fig. 6A**). This approach allowed us to compare 3’ UTR isoform distributions among the three mutants.

**Figure 6.**
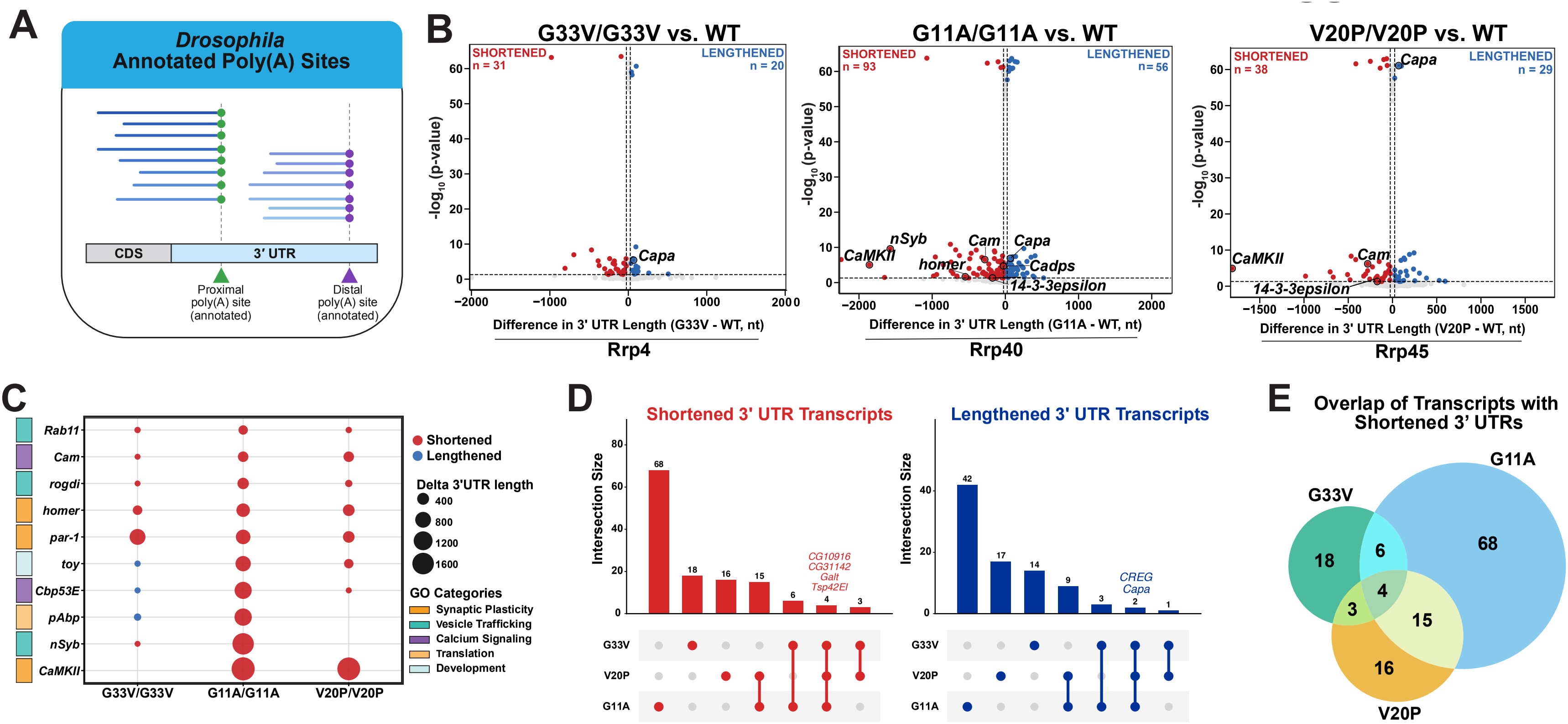
RNA exosome dysfunction results in numerous 3’ UTR architectural changes. **(A)** Schematic representing sequencing and identification of annotated proximal (green) and distal (purple) poly(A) sites. **(B)** Volcano plots representing the length differences in 3’ UTR length of transcripts in RNA exosome mutants Rrp4-G33V/G33V, Rrp40-G11A/G11A, and Rrp45-V20P/V20P versus wildtype controls. 3’ UTR length is represented in nucleotides. Transcripts with shorter 3’ UTR lengths are depicted in red, and transcripts with longer 3’ UTR lengths are depicted in blue. Key neuronal transcripts are annotated in black. **(C)** Dot plot representing neuronal transcripts with 3’ UTR architecture shortening (red) and lengthening (blue) for Rrp4-G33V/G33V, Rrp40-G11A/G11A, and Rrp45-V20P/V20P compared to wildtype controls. The size of the circle represents the magnitude in 3’UTR length change (delta). Gene enrichment ontology pathway associated with each transcript is highlighted on the left. **(D)** Comparative analysis of shortening (red) and lengthening (blue) transcripts across G33V/G33V, G11A/G11A, and V20P/V20P represented as upset plots. The number of overlaps of each comparison is represented as intersection size. Transcripts that are shared across all 3 mutants are highlighted.

We identified mutation-dependent differences in 3’ UTR architecture, with Rrp4-G33V/G33V exhibiting 31 shortened and 20 lengthened 3’ UTRs, Rrp40-G11A/G11A exhibiting 93 shortened and 56 lengthened 3’ UTRs, and Rrp45-V20P/V20P exhibiting 38 shortened and 29 lengthened 3’ UTRs (**Fig. 6B**). Although all three mutations alter 3’ UTR isoform representation, Rrp40-G11A/G11A exhibits the greatest number of changes and a pronounced bias toward shorter 3’ UTRs. Among the affected transcripts, we identified genes in synaptic plasticity, vesicle trafficking, calcium signaling, translation, and neuronal development, including *Rab11*, *Cam*, *rodgi*, *homer*, *par-1*, *toy*, *Cbp53E*, *pAbp*, *nSyb*, and *CaMKII* (**Fig. 6C**). Several neuronal transcripts exhibit substantial 3’ UTR shortening in Rrp40-G11A/G11A mutants, whereas the magnitude and direction of changes differed among mutants.

To determine whether these changes affected common or distinct transcript populations, we compared shortened and lengthened 3’ UTR transcripts among the three mutants. UpSet analysis reveals that most changes were mutation-specific, with Rrp40-G11A/G11A exhibiting the largest number of uniquely shortened (n=68) and lengthened (n=42) transcripts (**Fig. 6D**). Rrp4-G33V/G33V and Rrp45-V20P/V20P exhibit fewer unique changes, with 18 and 16 uniquely shortened transcripts and 14 and 17 uniquely lengthened transcripts, respectively. Further examination of shortened 3’ UTR transcripts reveals limited overlap among mutants, with only four transcripts shared among all three (**Fig. 6E**). These findings indicate that mutations in individual RNA exosome subunits alter 3’ UTR architecture of largely distinct populations.

We next investigated whether transcripts exhibiting altered 3’ UTR lengths are associated with distinct biological processes. Gene ontology analysis of mutation-specific shortened and lengthened transcript sets reveals differences in functional enrichment (**Fig. S5A**). Transcripts with shortened 3’ UTRs in Rrp40-G11A/G11A mutants are enriched for processes related to transport and secretion, whereas shorter transcripts in Rrp4-G33V/G33V are associated with organelle localization and endosomal processes. Rrp45-V20P/V20P exhibits enrichment of categories related to cellular redox and metabolic processes. Lengthened transcript sets also show mutation-dependent enrichment, including ion homeostasis in Rrp4-G33V/G33V and secretion-related processes in Rrp45-V20P/V20P. The findings suggest that individual RNA exosome mutations alter the 3’ UTR architecture of transcripts associated with distinct biological functions.

To determine whether transcripts exhibiting 3’ UTR shortening share common sequence features, we examined nucleotide composition surrounding the annotated proximal polyadenylation sites associated with shortened isoforms in each mutant (**Fig. S5B**). Although the three mutations affect largely nonoverlapping transcript classes, sequence logos reveal broadly similar polyadenylation-site motifs among mutants. These observations suggest that local polyadenylation-site sequence features alone may not account for the mutation-specific patterns of 3’ UTR remodeling.

Together, these findings identify mRNA 3’ UTR architecture as an additional dimension of transcriptome disruption that differs depending on the RNA exosome subunit affected. We next investigated whether changes in neuronal 3’ UTR architecture coincide with changes in overall transcript abundance.

### Transcript accumulation masks isoform-specific depletion in RNA exosome mutants and alters protein abundance

Given the extensive transcriptomic changes in Rrp40-G11A/G11A mutants, we focused on this genotype to examine the relationship between neuronal transcript abundance and 3’ UTR isoform representation. Comparative analysis reveals limited overlap between neuronal transcripts exhibiting altered abundance and those exhibiting changes in 3’ UTR architecture (**Fig. 7A**). Of the 21 neuronal transcripts exhibiting 3’ UTR shortening, only four also exhibit significant changes in overall transcript abundance. These findings suggest that transcript-level differential expression analyses alone do not fully capture the consequences of RNA exosome dysfunction on neuronal transcriptomes.

**Figure 7.**
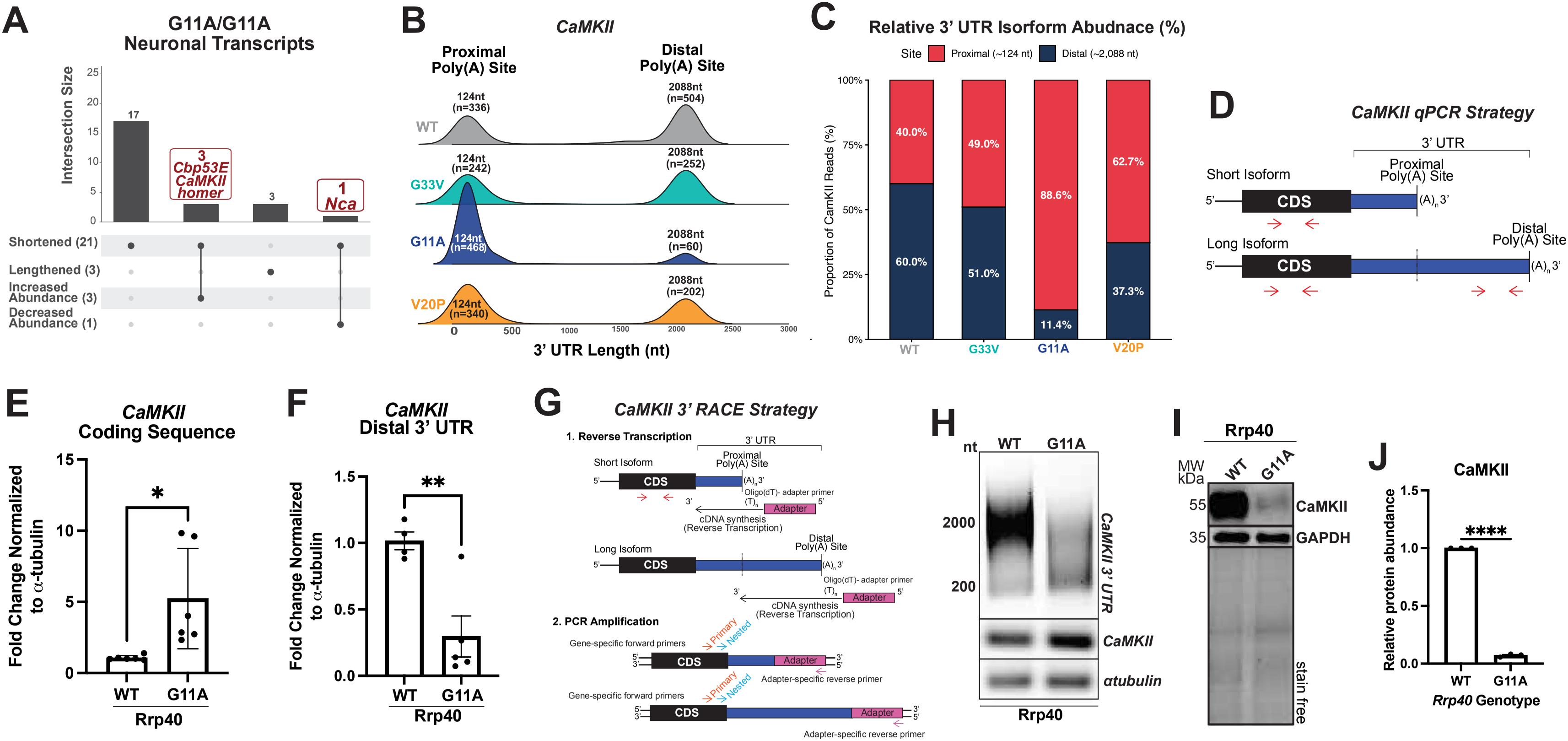
RNA exosome mutant Rrp40-G11A/G11A alters preference for longer 3’ UTR isoform of CAMKII. **(A)** Upset plot representing the relationship between 3’ UTR architecture changes and transcript abundance. Transcripts with shortened 3’ UTR with changes in transcript abundance are highlighted in red, including CamKII. **(B)** Ridge plot representing the number of reads that overlap with the proximal poly(A) site and distal poly(A) site of the CamKII 3’ UTR in WT (gray), Rrp4-G33V/G33V (teal), Rrp40-G11A/G11A (blue), and Rrp45-V20P/V20P (orange). The proximal poly(A) site was recorded at 124 nucleotides following the CamKII stop codon, and the distal poly(A) site was recorded at 2088 nucleotides. The density of RNA reads at each position is represented by the magnitude of peaks at each site, total number of reads are reported in parenthesis. **(C)** Bar plot showing relative CamKII poly(A) site usage in Rrp4-G33V, Rrp40-G11A, and Rrp45-V20P mutants compared with wild-type controls. Percentages represent the proportion of CamKII reads corresponding to proximal (red) and distal (blue) 3’ UTR isoforms for each genotype. **(D)** Schematic representing the CamKII coding sequence (CDS) in black, 3’ UTR, and poly(A) tail. Proximal and distal poly(A) sites are represented in blue within the 3’UTR. qPCR primer locations are depicted in red. **(E)** Quantification of normalized cDNA expression of the *CamKII* coding region (CDS) in D. cDNA levels were normalized to both the alpha tubulin loading control and WT/WT (n=6). Statistics were calculated using Welch’s t test. (*p<0.05) **(F)** Quantification of normalized cDNA expression of the distal poly(A) site in D. cDNA levels were normalized to both the alpha tubulin loading control and WT/WT (n=4). Statistics were calculated using Welch’s t test. (**p<0.01) **(G)** Schematic representing the 3’ Rapid Amplification of cDNA Ends (3’ RACE) workflow. PCR primers for the CamKII coding sequence control are shown in red, and primer locations for primary and nested 3’ RACE PCR amplification are shown in red and blue, respectively. **(H)** DNA gel representing results from 3’ RACE of CamKII 3’ UTR isoforms in WT/WT and G11A/G11A. The lower band represented the proximal PAS (∼200 nt), and the higher band represents the distal PAS (∼2000 nt). CamKII coding levels was probed for using a traditional polymerase chain reaction, and alpha tubulin was used as a loading control. **(I)** Representative immunoblots of CaMKII monomeric and multimeric protein levels in neuronal-enriched head tissue from Rrp40-G11A/G11A and WT control flies. GAPDH and Stain-free total protein imaging are shown as a loading control. **(J)** Quantification of CaMKII monomeric protein abundance normalized to total protein levels and compared to WT/WT controls. Data represent mean ±SEM from n = 3 independent replicates. Statistical significance was determined by Welch’s t test (****p<0.0001).

Among the affected neuronal transcripts, we identified *CaMKII*, which encodes calcium/calmodulin-dependent protein kinase II, a key regulator of synaptic plasticity, learning, and memory^42–44^. Examination of individual *CaMKII* transcripts reveals two predominant 3’ UTR isoforms, approximately 124 and 2,088 nucleotides in length (**Fig. 7B**). *CaMKII* architecture is particularly intriguing given the learning and memory deficits we previously reported in Rrp40-G11A/G11A mutants^23^. Quantification of isoform representation reveals a pronounced shift toward the shorter isoform in Rrp40-G11A/G11A mutants, increasing from 40% in wildtype controls to 88.6% in mutants (**Fig. 7C**). In contrast, Rrp4-G33V/G33V and Rrp45-V20P/V20P mutants exhibit more modest increases in the relative representation of the shorter isoform, reaching 49% and 62.7%, respectively (**Fig. 7C**). Thus, individual RNA exosome mutations differentially alter *CaMKII* 3’ UTR architecture, with Rrp40-G11A/G11A producing the most pronounced shift.

To independently validate these findings and distinguish changes in overall transcript abundance from isoform-specific changes, we performed qPCR targeting the *CaMKII* coding sequence and the distal 3’ UTR unique to the long isoforms (**Fig. 7D**). qPCR targeting the coding sequence reveals an approximately five-fold increase in *CaMKII* transcript abundance in Rrp40-G11A/G11A mutants compared with wildtype controls (**Fig. 7E**). In contrast, qPCR targeting the distal 3’ UTR reveals an approximately 70% reduction in transcripts containing the extended 3’ UTR (**Fig. 7F**). Consistent with these observations, 3’ RACE (Rapid Amplification of 3’ cDNA ends) reveals a pronounced reduction in the long *CaMKII* 3’ UTR isoform in Rrp40-G11A/G11A mutants (**Fig. 7G-H**).

To investigate whether altered *CaMKII* 3’ UTR architecture is accompanied by changes in protein abundance, we performed immunoblotting using protein lysates from wildtype Rrp40-G11A/G11A mutant head tissue. Immunoblot analysis reveals a pronounced reduction in CaMKII protein levels (**Fig. 7I**). Quantification shows a greater than 90% reduction of CaMKII in Rrp40-G11A/G11A mutants relative to wildtype controls (**Fig. 7J**). Notably, this reduction occurs despite an approximately five-fold increase in overall *CaMKII* transcript abundance but coincides with depletion of transcripts containing the extended 3’ UTR. These findings reveal a striking discordance between overall transcript abundance and protein abundance, raising the possibility that altered 3’ UTR architecture influences CaMKII transcription, localization, or protein stability

Together, these findings demonstrate that RNA exosome dysfunction can produce opposing effects on the abundance of mRNA isoforms originating from the same gene. Despite an overall increase in *CaMKII* transcript abundance, transcripts containing the extended 3’ UTR are significantly depleted. This isoform-specific depletion coincides with a pronounced change in CaMKII protein abundance. Thus, transcript accumulation can mask isoform-specific depletion and opposing changes in protein abundance, revealing a dimension of RNA exosome dysfunction not captured by conventional transcript-level differential expression analyses.

## Discussion

The RNA exosome is essential for cellular RNA homeostasis^3, 36, 45^, yet pathogenic variants in individual structural subunits give rise to genetically distinct disorders with overlapping but divergent clinical manifestations^6, 19, 20, 31^. Whether these disorders arise from disruption of a common RNA surveillance program or reflect differential requirements for individual RNA exosome subunits remains poorly understood. Here, we show that perturbation of three RNA exosome structural subunits, Rrp4, Rrp40, and Rrp45, produces distinct organismal, neuronal, and transcriptomic consequences in *Drosophila*. Importantly, our findings reveal that RNA exosome dysfunction not only alters transcript abundance but also disrupts mRNA 3’ UTR architecture. These findings establish a broader role for the RNA exosome in maintaining the molecular diversity of the neuronal transcriptome.

The structural subunits of the RNA exosome coordinate substrate recognition, cofactor recruitment, and delivery of RNA substrates to associated catalytic ribonucleases^4, 14–16, 36^. Although these subunits function within the same complex, depletion of individual subunits produces distinct morphological consequences in the mushroom bodies and eyes. Similarly, pathogenic substitutions in Rrp4, Rrp40, and Rrp45 produce neurological phenotypes that differ in severity, anatomical manifestation, and age of onset^19, 20, 31^. These differences coincide with widespread or selective reductions in the abundance of structural RNA exosome components, suggesting that individual mutations differentially compromise RNA exosome homeostasis. The possibility that RNA exosome components contribute differentially to cellular RNA metabolism was previously proposed through the exozyme model^46^. While our findings do not establish functionally distinct RNA exosome assemblies, they show that perturbations affecting individual structural components are not biologically equivalent. Additional allelic comparisons will be important for distinguishing subunit-dependent effects from those attributable to specific amino acid substitutions.

Do mutations in individual RNA exosome subunits disrupt a common RNA surveillance program or compromise activity toward specific classes of RNA? Our findings support elements of both possibilities. All three mutants exhibit a predominance of transcript accumulation, consistent with impaired RNA degradation, yet differ substantially in the magnitude and identity of affected transcripts. The transcriptomic similarity between Rrp40-G11A/G11A and Rrp45-V20P/V20P mutants is particularly intriguing given their divergent neurological phenotypes and substantially different patterns of RNA exosome subunit abundance. This discordance suggests that the extent of subunit depletion alone may not predict the molecular consequences of RNA exosome dysfunction. Similarly, the magnitude of transcriptomic disruption does not necessarily predict neuronal vulnerability. Rather, vulnerability may depend on the identities of affected RNAs and the cellular contexts in which dysregulation occurs. This interpretation is consistent with our previous findings of cell type-specific consequences of RNA exosome dysfunction in the fly brain^23^, convergence of tissue-specific RNA dysregulation on mitochondrial homeostasis^24^, and altered developmental progression in human cerebellar organoids^25^.

The distinct patterns of RNA exosome subunit abundance observed in the mutants provide a potential biochemical basis for their divergent phenotypes. Rrp40-G11A/G11A mutants exhibit significant reductions in all seven examined structural subunits, encompassing both the cap and core of the RNA exosome, consistent with the severity of their neuronal phenotypes. In contrast, Rrp4-G33V/G33V and Rrp45-V20P/V20P mutants show more selective changes. Notably, reduced Rrp45 abundance emerges as a common molecular feature of all three mutants, raising the possibility that impaired Rrp45 homeostasis contributes to shared aspects of RNA dysregulation. However, the divergent molecular and neuronal phenotypes suggest that reduced Rrp45 abundance alone is insufficient to explain the consequences of individual mutations. The effects of individual substitutions extend beyond structurally adjacent components, suggesting that perturbation of one subunit can influence the steady-state abundance of spatially distinct components of the complex. Given the distinct structural positions of individual subunits and their contributions to RNA substrate recognition and cofactor recruitment^14, 15, 36^, these changes may have consequences beyond a uniform reduction in RNA exosome activity. Indeed, the pathogenic EXOSC3-W238R substitution has been shown to weaken the interaction between the RNA exosome and Mpp6, a cofactor that facilitates MTR4-dependent delivery of RNA substrates to the complex^47^. This observation establishes a precedent for pathogenic substitutions selectively compromising cofactor interactions. Whether the distinct molecular and neuronal phenotypes reported here arise from differential effects on complex assembly, cofactor recruitment, or activity toward specific RNA classes remains an important question.

A major finding of this study is that RNA exosome dysfunction alters mRNA 3’ UTR architecture. Neurons exhibit extensive 3’ UTR diversity, providing regulatory platforms for RNA localization, stability, and translation^27–29^. Mutations in *Rrp4*, *Rrp40*, and *Rrp45* alter the representation of mRNA isoforms with distinct 3’ UTR lengths, predominantly affecting nonoverlapping transcript classes. Moreover, many neuronal transcripts exhibiting altered 3’ UTR architecture do not exhibit significant changes in overall abundance. These findings identify the RNA exosome as a contributor to maintaining neuronal transcript architecture and reveal a dimension of RNA surveillance overlooked by transcript-level differential expression analysis.

How does the RNA exosome influence the representation of mRNA isoforms generated through alternative cleavage and polyadenylation? At least two non-mutually exclusive mechanisms could account for our observations: altered polyadenylation site selection and selective RNA degradation of mRNA isoforms. We identified increased abundance of transcripts encoding RNA processing factors, including *CstF64*, *Pabp2*, and *elav,* in RNA exosome mutants. *Elav*-family proteins promote neuronal 3’ UTR extension in *Drosophila*^37–39^. Paradoxically, increased *elav* transcript abundance in Rrp40-G11A/G11A mutants coincides with extensive 3’ UTR shortening. Critically, individual mRNA isoforms may differ in their susceptibility to RNA exosome-dependent degradation. Recent identification of nuclear RNA degradation code recognized by the PAXT complex shows how RNA processing features can influence substrate recognition^30^. Thus, while alternative polyadenylation generates transcript diversity, selective RNA degradation may determine which isoforms persist. Distinguishing changes in isoform production from changes in turnover will be crucial for defining this regulatory relationship.

The opposing changes in *CaMKII* transcript abundance and 3’ UTR isoform representation illustrate the importance of examining RNA surveillance at isoform-level resolution. *CaMKII* encodes a key regulator of synaptic plasticity, learning, and memory^42–44^, making altered regulation of this transcript particularly intriguing given the learning and memory deficits we previously reported in Rrp40-G11A/G11A mutants^23^. Despite substantial accumulation of *CaMKII* mRNA, transcripts containing the extended 3’ UTR are depleted. Strikingly, depletion of the extended 3’ UTR isoform coincides with a greater than 90% reduction in CaMKII protein levels, despite an approximately five-fold increase in overall transcript abundance. This discordance raises the possibility that altered 3’ UTR architecture influences *CaMKII* translation or protein stability, potentially contributing to neurological phenotypes associated with RNA exosome dysfunction. Thus, increased transcript abundance can mask loss of individual isoforms with distinct post-transcriptional regulatory properties. In neurons, where extended 3’ UTRs contribute to spatial and activity-dependent gene expression, such changes could have profound functional consequences^28^. Our findings therefore challenge the interpretation of transcript accumulation as a uniform molecular consequence of impaired RNA degradation and underscore the limited utility of transcript abundance as a predictor of protein abundance.

Another potentially important consequence of RNA exosome dysfunction is the dysregulation of transcripts encoding RNA binding proteins. Among the transcripts increased in abundance in all three mutants, we identified *spen*, which our functional analyses reveal is required for normal mushroom body and eye morphology. Previous studies show that disrupting individual RNA binding proteins can alter neuronal RNA metabolism and function^37, 38, 48^. Although *spen* overexpression does not reproduce the morphological abnormalities associated with RNA exosome depletion, altered expression or activity of RNA binding proteins could amplify the consequences of impaired RNA surveillance by influencing additional classes of RNA.

The coincident occurrence of pronounced mushroom body and eye abnormalities following depletion of *Rrp40*, *Rrp45*, or *spen* also raises the possibility that these structures share sensitivity to specific RNA-dependent processes. *Spen* promotes pigment cell survival during pupal development by preventing apoptosis^41^, although whether it performs a similar function in mushroom body neurons remains unknown. The relationship between brain and eye phenotypes is particularly interesting given the retinal and neurological manifestations associated with pathogenic EXOSC2 variants^19, 35^. Identifying shared RNA regulatory requirements between these tissues may provide insight into their vulnerability to impaired RNA surveillance.

Together, our findings demonstrate that the identity of affected RNA exosome subunits influences the molecular and neurological consequences of impaired RNA surveillance. More broadly, this work expands the role of the RNA exosome in neuronal gene expression beyond controlling transcript abundance to maintaining the relative representation of molecularly distinct mRNA isoforms. The discordance between *CaMKII* transcript and protein abundance further highlights the potential importance of RNA exosome-dependent maintenance of transcriptome architecture for protein homeostasis. We propose that neuronal RNA homeostasis requires not only maintaining appropriate RNA abundance but also preserving transcriptome architecture. Disruption of this RNA-regulatory capacity represents an important and previously underappreciated contributor to neuronal vulnerability.

## RESOURCE AVAILABILITY

### Lead contact

- Requests for further information and resources should be directed to and will be fulfilled by the lead contact, Derrick J. Morton.

### Materials availability

**(I)** All unique/stable reagents generated in this study are available from the lead contact with a completed materials transfer agreement.

### Data and code availability

- RNA-Seq data have been deposited at NCBI GEO under accession number [GSE337354] and are publicly available as of the date of publication.
- Nanopore-based data are deposited at the NIH Sequence Read Archive (SRA) under BioProject: PRJNA1480847.
- All scripts used to analyze this dataset are available on the Morton lab GitHub at themortonlab/flyprojects: DEseq2 asRNA and NEMG analysis 2026 (Version v2.2) and Zenodo (https://doi.org/10.5281/zenodo.23850285.
- Any additional information required to reanalyze the data reported in this paper is available from the lead contact upon request.

## Acknowledgements

This work was supported by a National Institutes of Health R01 grant (NS131620), Alfred P. Sloan Research Fellowship in Neuroscience award (FG-2023-20698) to D.J.M, and an NIH/NIGMS MIRA (R35GM130370) to G.F.C. L.A.H. was supported by the National Science Foundation Graduate Research Fellowship Program and a University of Southern California Provost Fellowship.

## Author Contributions

Conceptualization, L.A.H. and D.J.M.; Methodology, L.A.H., D.J.M.; Investigation, L.A.H., M.J.M., M.R., A.B., Y.X., K.H.,; Writing—original draft, L.A.H. and D.J.M.; Writing—review & editing, L.A.H., D.J.M.; Funding acquisition, L.A.H., G.F.C., D.J.M.; Resources, D.J.M; Supervision, D.J.M.

## Material and Methods

### Fly Husbandry and *Drosophila* Lines

All flies were maintained on standard agar/dextrose/cornmeal/yeast medium at 25°C under a 12h light/12 h dark cycle. Unless otherwise indicated, age-matched adult flies were used for all experiments. The Rrp4-G33V/G33V, Rrp40-G11A/G11A, and Rrp45-V20P/V20P lines used in this study were generated previously by CRISPR/Cas9-mediated genome editing (BestGene, Inc., CA) and have been described. These alleles model disease-associated substitutions in the *Drosophila* ortholog of the human RNA exosome subunit EXOSC2, EXOSC3, and EXOSC9, respectively. CRISPR-edited control flies were used as controls. To deplete the RNA exosome in the mushroom body and eye the OK107 GAL4 driver line (BDSC# 854) was used in conjunction with RNA exosome RNA interference (RNAi) UAS responder lines (BDSC #62834 (Rrp40), BSDC #58202 *Rrp45, and VDRC #26309 (Rrp4)).

### Adult Head Collection for Nanopore Sequencing

Adult flies of the indicated genotypes and ages were anesthetized using CO_2_ and transferred to a chilled dissection surface. Whole heads were separated from bodies using fine forceps under a stereomicroscope. Heads were collected directly into pre-chilled microcentrifuge tubes on dry ice and stored at -80°C until RNA extraction. For each biological replicate, heads were pooled from age-matched flies of the same genotype. Total RNA was subsequently isolated from pooled heads and used for in vitro polyadenylation and Oxford Nanopore cDNA sequencing.

### Oxford Nanopore Sequencing

Adult head (neuronal-enriched) tissues were dissected from age-matched (Day 1) Rrp4-G33V/G33V, Rrp40-G11A/G11A, and Rrp45-V20P/V20P RNA exosome mutants and wildtype controls. Total RNA was isolated using standard phenol-chloroform extraction methods and quantified prior to library preparation. To enable sequencing of non-polyadenylated transcripts, including antisense RNAs and other RNA exosome-sensitive biotypes, total RNA samples were subjected to *in vitro* polyadenylation using E. coli Poly(A) polymerase (New England Biolabs, M0276S) according to the manufacturer’s instructions. Polyadenylated RNA was subsequently purified by phenol-chloroform extraction followed by ethanol precipitation. Sequencing libraries were generated from approximately 200 ng of in vitro polyadenylated RNA using Oxford Nanopore Technologies (ONT) PCR-cDNA Barcoding Kit (SQK-PCB111.24) following the manufacturer’s protocol. Barcoded libraries were pooled and sequenced on PromethION R10.4.1 flow cells (FLO-PRO114M) using a P2 Solo sequencing device for 24 hours. Raw sequencing data were basecalled in real time using MinKNOW (V6.8.11) with Dorado (v7.11.2) employing default cDNA-PCR basecalling model.

### Data processing and computational analysis

Reads were aligned to *Drosophila melanogaster* reference genome (FlyBase release r6.66) using minimap2 (v2.30). Gene-level counts were quantified using featureCounts, and genes with fewer than 10 counts across all samples were excluded from downstream analyses. Differential gene expression analysis was performed in R (v4.5.2) using DESeq2 (v1.50.2). For exploratory data visualization, unsupervised clustering, and principal component analysis (PCA), count data were normalized using the regularized log transformation (rlog). Statistically significant differentially expressed genes were defined by Benjamini–Hochberg adjusted p-values (padj < 0.05) and log2 fold-change thresholds, with results visualized using EnhancedVolcano, pheatmap, and ggplot2. To identify enriched biological pathways, Gene Set Enrichment Analysis (GSEA) was performed on genes ranked by log2 fold-change using the clusterProfiler R package and the *Drosophila melanogaster* Gene Ontology (GO) database.

### Differential 3’ UTR Length and Isoform Analysis

To evaluate 3’ UTR lengths from Oxford Nanopore long-read sequencing data, transcript coordinates were derived from annotated BED files, and individual 3’ UTR lengths were calculated as the strand-specific distance between the stop codon and the terminal 3’ polyadenylation site. To identify mutant-specific alterations, transcripts detected in each RNA exosome mutant (Rrp4G33V, Rrp40G11A, and Rrp45V20P) were compared against wildtype (WT) replicates using set subtraction to identify isoforms absent in wildtype control flies. Only genes that were consistently distinct across all tested WT replicates were retained as high-confidence candidates for each genotype. Shared versus genotype-specific 3’ UTR alterations across the three RNA exosome mutants were evaluated and visualized using the UpSetR package in R. Computational validation of 3’ UTR length distributions between mutant and wild-type samples was performed using ridgeline density plots (ridge plots).

### Locomotor Function Assay

Negative geotaxis assays were performed as described ^48^ with minor modifications. Newly eclosed *Rrp4, Rrp40, and Rrp45* mutant and wild type fliea were collected on day 0, divided into groups of 10-12, and housed in separate vials. For each trial, age-matched cohorts were transferred into a 25-ml graduated cylinder, and climbing ability was assessed as described.

### Immunoblotting

Protein lysates (20µg) from fly heads were resolved on 4–20% Criterion TGX polyacrylamide gels (BioRad) and transferred to nitrocellulose membranes. Membranes were blocked for 5-10 minutes in Everyblot Blocking Buffer (BioRad, Cat#12010020) and incubated overnight at 4°C with primary antibodies diluted in blocking buffer. Detection was performed using species-specific horseradish peroxidase (HRP)-conjugated secondary antibodies (Invitrogen) and enhanced chemiluminescence (ECL, Sigma). Primary antibodies include rabbit anti--Csl4, -Rrp4, -Rrp40, -Ski6, -Rrp46, -Mtr3, -Rrp45 (custom made with Pacific Immunology), rabbit anti-CamKII (Thermo Fisher Scientific, Cat#MA5-47195), and mouse anti-GAPDH (Proteintech).

### Quantitative PCR

Adult head (neuronal-enriched) tissues were dissected from age-matched (Day 1) Rrp4-G33V/G33V, Rrp40-G11A/G11A, and Rrp45-V20P/V20P RNA exosome mutants and wildtype controls. Total RNA was isolated using standard phenol-chloroform extraction methods and quantified using Nanodrop spectrophotometer. Prior to reverse transcription, RNA was treated with Turbo DNase (Thermo Fischer Scientific Cat# AM2238) according to manufacture instructions to remove DNA contaminants. 1µg of DNase-treated total RNA were reverse transcribed to generate complementary DNA using the iScript Reverse Transcription Supermix (Bio-Rad, Cat# 1708841). 10ng of cDNA was used as a template for quantitative real-time (qPCR) using Itaq Universal SYBR (Bio-Rad, Cat# 1725122). Results were generated using the Bio-Rad CFX Maestro Software and analyzed using the ΔΔCT method and normalized to alpha tubulin as fold change relative to control.

### 3’ Rapid Amplification of Complementary Ends (RACE)

Adult head (neuronal-enriched) tissues were dissected from age-matched (Day 1) Rrp40-G11A/G11A RNA exosome mutant and wildtype control. High quality DNase-treated RNA was isolated using the Zymo Quick-RNA miniprep kit following manufacture instructions. The 3’ RACE workflow was conducted using the 3’ RACE System for Rapid Amplification of cDNA Ends (Invitrogen, Cat# 18373-019). First strand cDNA synthesis from 1µg of total RNA was performed using the SuperScript™ II RT and an adapter primer. Following cDNA synthesis, the RNA template is removed using RNase H. Amplification of the *CamKII* target cDNA was performed using gene-specific forward primers, the Abridged Universal Amplification Primer (AUAP) and Platinum *Taq* DNA polymerase (Thermo Scientific, Cat#10966018). The primary PCR gene-specific forward primer was designed upstream of the stop codon of *CamKII* to capture both the proximal and distal poly(A) site isoforms. A second, “nested” PCR amplification was performed using a different forward primer downstream of the first forward primer to enhance 3’ RACE specificity. The primary PCR products served as the DNA template for nested PCR.

### Quantification and statistical analysis

Statistical analyses and data presentation were constructed using GRAPHPAD Prism 10 (GraphPad Software, San Diego, CA, USA). All results are represented as mean ± SEM. Statistical significance was determined using either a Welch’s t-Test or an ordinary one-way ANOVA. For all statistical analyses, differences were considered significant if *p* < 0.05. Confocal microscopy image processing and quantification were performed using Imaris software and ImageJ.

## Supplemental Figure Legends

**Supplemental Figure 1.**
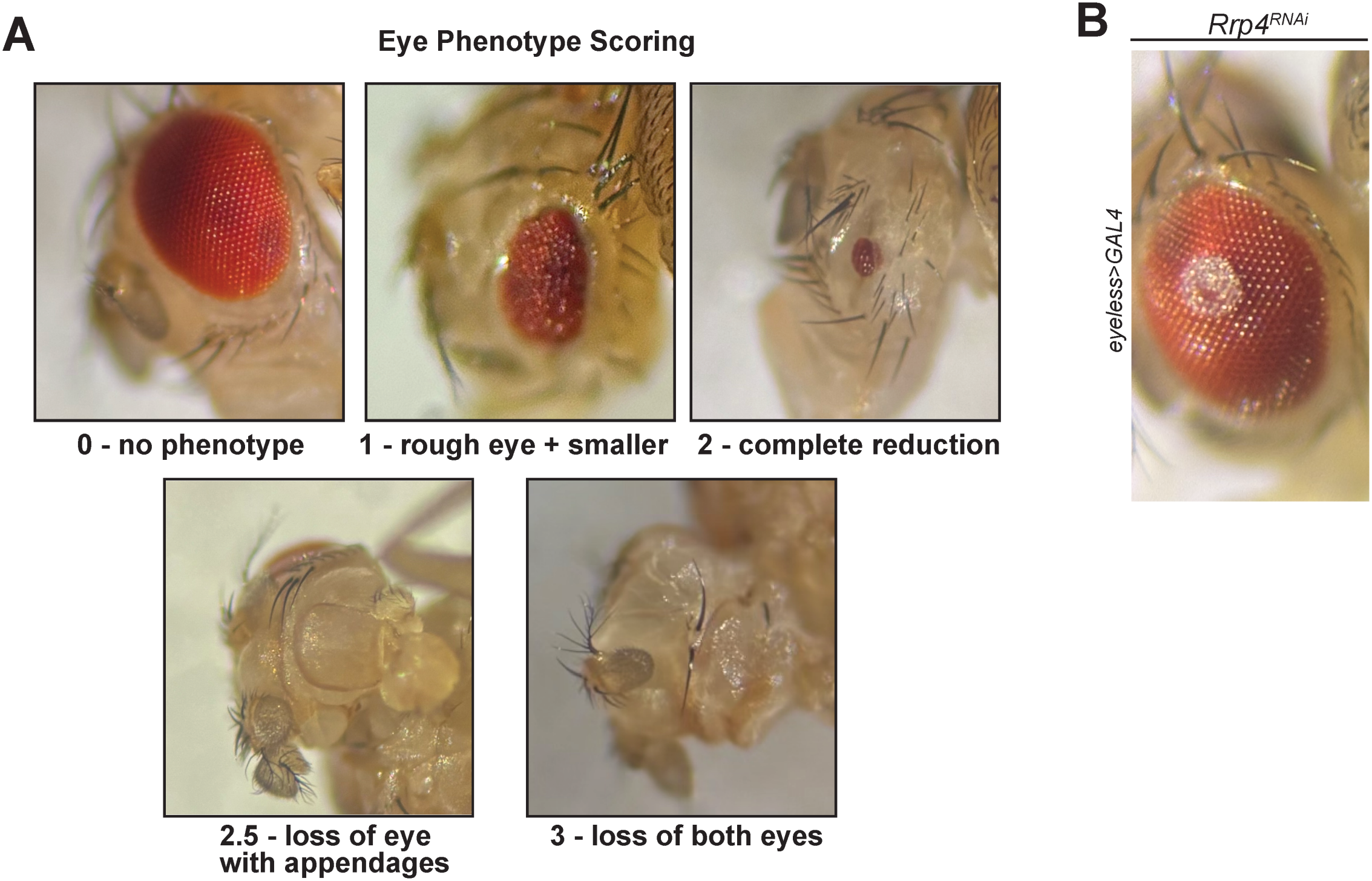
Depletion of RNA exosome subunit Rrp4 causes eye phenotype. **(A)** Representative eye phenotypes used for severity scoring. **(B)** Representative eye phenotype of Rrp4 depletion in fly eye using eyeless Gal4 driver.

**Supplemental Figure 2.**
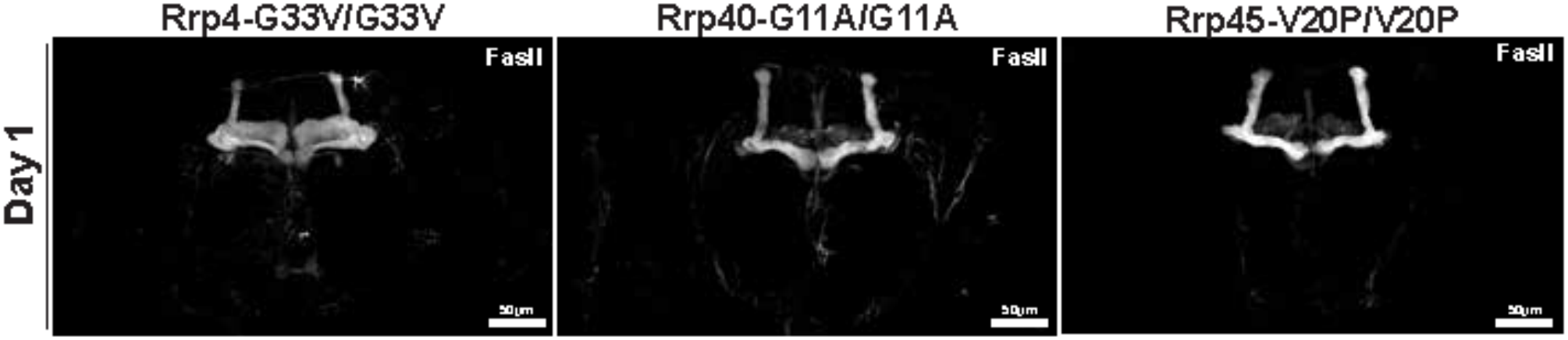
RNA exosome depletion results in extension of mushroom body β lobes. Representative max intensity projection images of fasciclin II (FasII) staining of mushroom body lobes of Day 1 Rrp4-G33V/G33V, Rrp40-G11A/G11A, and Rrp45-V20P/V20P fly brains.

**Supplemental Figure 3.**
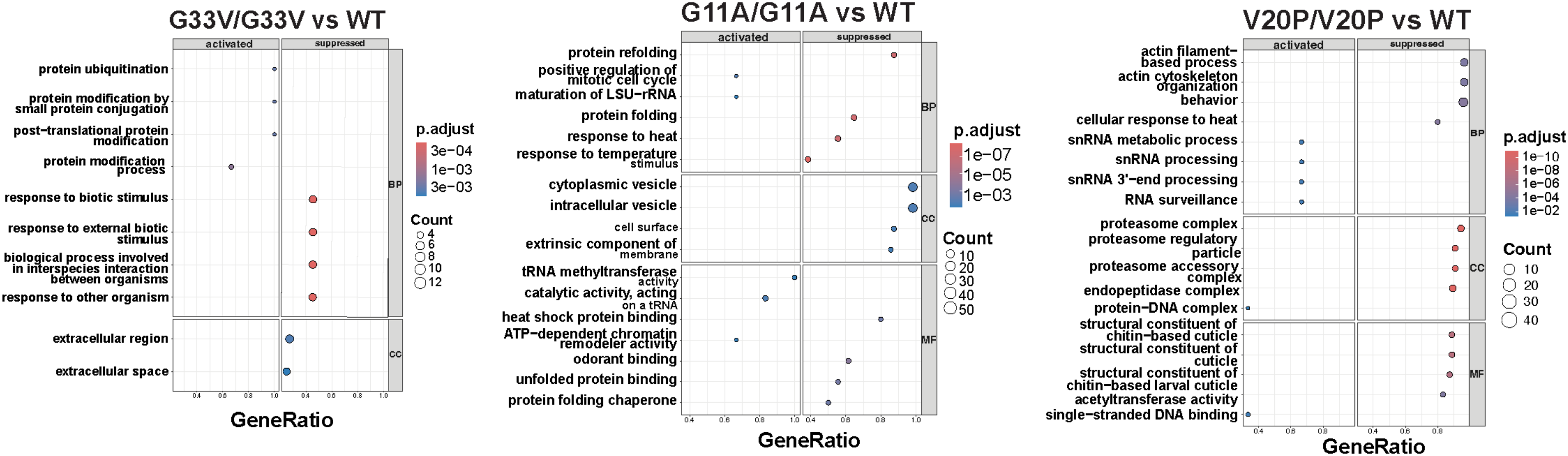
Gene Ontology (GO) Enrichment Analysis of differentially expressed genes in RNA exosome mutants compared to wildtype controls. Dot plot representation of GO enrichment analysis for pathways activated and suppressed in Rrp4-G33V/G33V, Rrp40-G11A/G11A, and Rrp45-V20P/V20P.

**Supplemental Figure 4.**
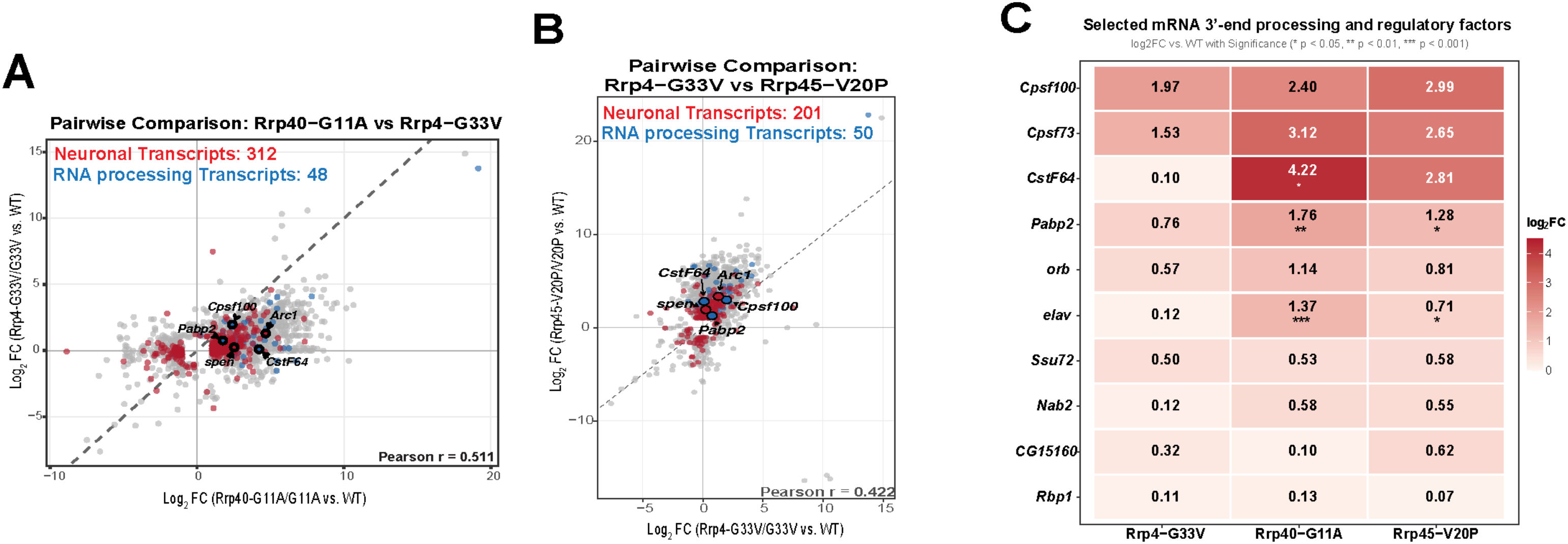
Distinct RNA exosome pathogenic variants disproportionately alter transcriptomic dysregulation of neuronal and RNA processing transcripts. **(A)** Scatterplot representing the pairwise comparison of log2 fold changes of differentially expressed transcripts in Rrp40-G11A/G11A vs Rrp4-G33V/G33V. **(B)** Scatterplot representing the pairwise comparison of log2 fold changes of differentially expressed transcripts in Rrp4-G33V/G33V vs Rrp45-V20P/V20P. **(C)** Heatmap illustrating the log2FoldChanges of transcripts involved in mRNA 3’-end processing and regulating in RNA exosome mutants compared to wildtype controls.

**Supplemental Figure 5.**
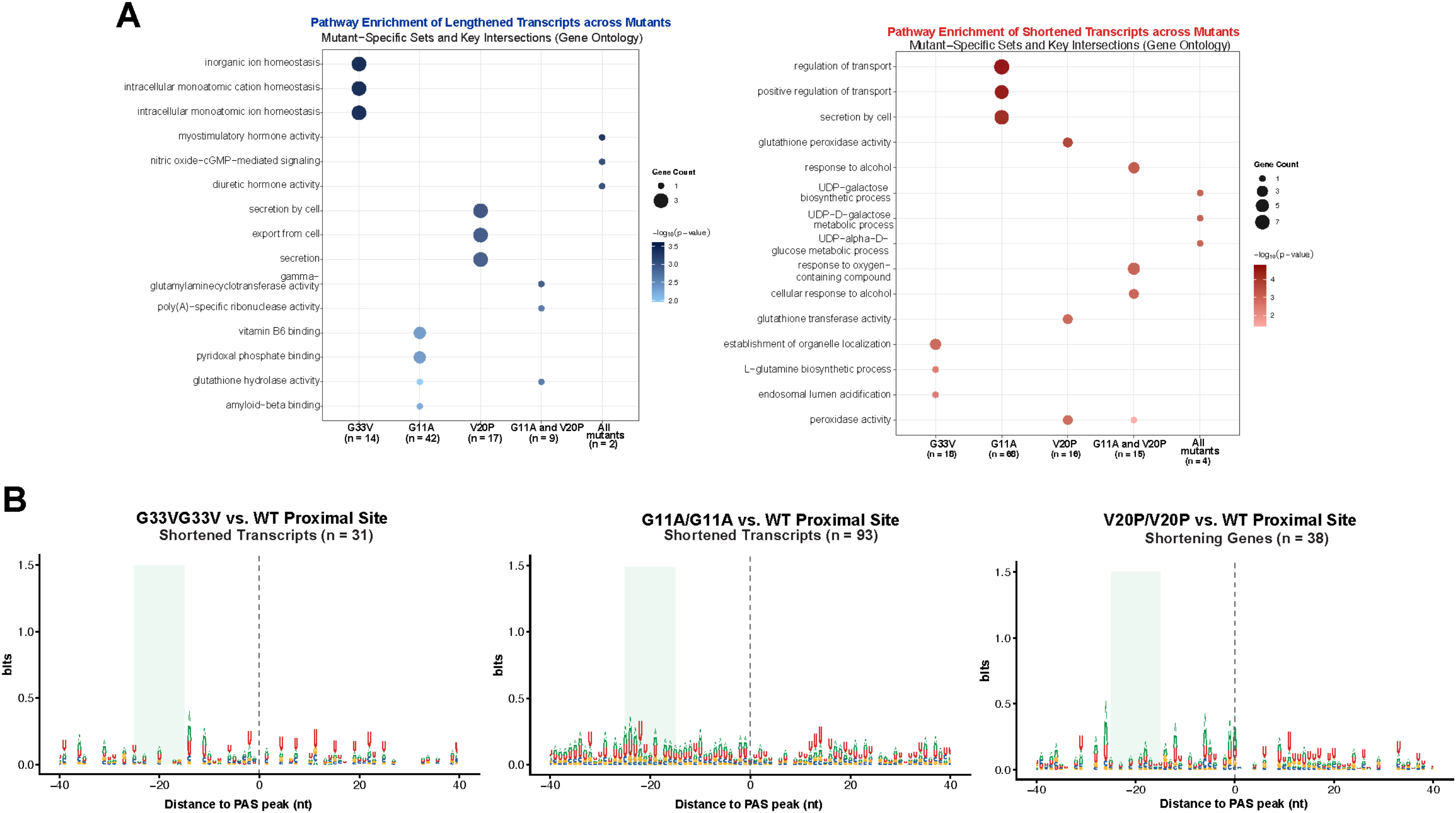
Pathway enrichment and motif analysis of differential 3’ UTR lengths in RNA exosome mutants. **(A)** Dot plot representing pathway enrichment analysis of lengthened (blue) and shortened (red) transcripts across mutants. **(B)** Motif enrichment analysis of the proximal polyA site sequence in transcripts that had a shortened 3’UTR in mutants compared to wildtype controls.

